# Pyruvate kinase is required for initiation of BNIP3/NIX-mediated mitophagy

**DOI:** 10.64898/2026.12.14.773854

**Authors:** Sophie R. Barron, Catherine E. Rodger, Juan Zapata-Muñoz, Ian G. Ganley

## Abstract

Mitophagy is a critical quality control pathway that removes damaged mitochondria to maintain mitochondrial health. However, it can also eliminate functional mitochondria that often occurs during development and differentiation, accompanying metabolic reprogramming from oxidative phosphorylation to glycolysis. This process requires NIX/BNIP3-mediated mitophagy and suggests a close link between metabolism and mitochondrial turnover. Here, we identify pyruvate kinase, the rate-limiting enzyme catalysing the final step of glycolysis, as a key regulator of this pathway. Using pyruvate kinase knockout cell lines, we show that its loss specifically blocks NIX-dependent mitophagy, without affecting damage-induced mitophagy or bulk autophagy. Pyruvate kinase activity is required for mitophagy initiation, as loss of the enzyme impairs both ULK1 recruitment and activation. Pyruvate kinase deficiency also increases AMPK-dependent ULK1 phosphorylation, indicating that pyruvate kinase regulates mitophagy, at least in part, through AMPK signalling. Consistent with this, AMPK inhibition partially restores mitophagy. Furthermore, we identified a novel AMPK-dependent phosphorylation site on NIX, supporting a model in which AMPK coordinates mitophagy in response to cellular energy status.

## INTRODUCTION

Mitophagy is a highly important catabolic pathway whereby mitochondria are engulfed by autophagosomes followed by lysosomal degradation. While this is considered to act as a quality control mechanism to recycle damaged mitochondria from cells, mitophagy can also degrade non-damaged mitochondria during development, cell differentiation and hypoxia (Martens and Ganley, 2026). Mitophagy under these conditions is typically mediated by the transcription factor, HIF1. Under normoxic conditions, HIF1α is hydroxylated by prolyl hydroxylases, which rapidly targets it for proteasomal degradation (Maxwell et al., 1999). The low oxygen levels during hypoxia prevents this hydroxylation from occurring, allowing HIF1α stabilisation and binding with its HIF1β counterpart. HIF1 can then translocate to the nucleus where it upregulates expression of its effector genes, including key mitophagy receptors BNIP3 and NIX (also known as BNIP3L) (Masoud & Li, 2015; Taylor & Scholz, 2022). NIX and BNIP3, two closely related and partially redundant outer mitochondrial membrane proteins, directly recruit the autophagic initiation machinery to mitochondria via directly binding WIPI2 and the ATG8s (Adriaenssens et al., 2024, Bunker et al., 2023, Novak et al., 2010). However, whether additional factors regulate initiation of this process, especially in the context of a cell’s metabolic status, remain to be determined.

Mitochondria are highly metabolic organelles that generate the majority of cellular ATP required to support normal cell function. Consequently, metabolic status is likely to play an important role in regulating mitochondrial turnover, ensuring that mitochondrial network remodelling can occur without compromising cellular energy homeostasis. Consistent with this idea, forcing cells to switch from glycolysis to oxidative phosphorylation by replacing glucose with galactose in the culture medium has been shown to inhibit multiple mitophagy pathways (Allen et al., 2013, MacVicar and Lane, 2014, Van Laar et al., 2011).

Conversely, metabolic reprogramming from oxidative phosphorylation towards glycolysis frequently occurs during development and differentiation. Differentiation of retinal ganglion cells, cardiomyocytes, induced neurons (iNeurons), and polarisation of M1 macrophages are all associated with a metabolic switch that coincides with HIF1-mediated mitophagy (Esteban-Martinez et al., 2017, Ordureau et al., 2021, Zhao et al., 2020). Importantly, HIF1-mediated mitophagy is required for the differentiation of both retinal ganglion cells and cardiomyocytes, where it facilitates the metabolic transition necessary for cellular maturation (Esteban-Martinez et al., 2017, Zhao et al., 2020). Together, these findings highlight a close relationship between metabolism and HIF1-mediated mitophagy, suggesting that metabolic pathways may play a central role in regulating this process.

In addition to HIF1 regulating NIX and BNIP3 expression, it also leads to increased expression of many glycolytic genes, including hexokinase 2, phosphofructokinase, and pyruvate kinase, as well as glucose transporter proteins (Semenza, 2010, Semenza et al., 1994). Pyruvate kinase (PK) catalyses the final and rate-limiting step of glycolysis, converting phosphoenolpyruvate (PEP) to pyruvate while generating ATP. As the terminal ATP-producing reaction in the glycolytic pathway, pyruvate kinase plays a key role in controlling glycolytic flux and cellular energy production. Its activity is tightly regulated by metabolic and signalling pathways, allowing cells to coordinate energy generation with nutrient availability and metabolic demand. In mammals, PK exists as four isoforms, PKL (liver), PKR (red blood cell), PKM1, and PKM2, which are encoded by two genes, *PKLR* and *PKM* (Israelsen and Vander Heiden, 2015). While PKL and PKR have a restricted tissue expression, PKM isoforms have a wider distribution and exhibit distinct properties that allow cells to adapt their metabolism to different physiological demands. PKM1 is tetrameric, constitutively active and predominantly expressed in highly energetic, terminally differentiated tissues such as skeletal muscle, heart and brain to maximise ATP production through oxidative metabolism (Israelsen and Vander Heiden, 2015). In contrast, PKM2 is expressed in proliferating cells, including embryonic tissues, stem cells and many cancer cells, and can exist in either a highly active tetrameric state or a less active dimeric form (Christofk et al., 2008). This dynamic regulation allows PKM2 to fine-tune glycolytic flux, diverting metabolic intermediates into anabolic pathways required for nucleotide, amino acid and lipid biosynthesis (Christofk et al., 2008, Yang and Lu, 2015). Consequently, while PKM1 primarily supports efficient energy production, PKM2 provides metabolic flexibility that enables cells to balance energy generation with the biosynthetic demands of growth, proliferation and adaptation to changing cellular environments.

With respect to mitophagy, the M2 isoform of PK is of particular interest as it itself has been found to act as a HIF1 coactivator where it binds HIF1 and increases expression of HIF1 target genes (Luo et al., 2011). PKM2 has also been implicated in mitophagy with overexpression of PKM2 increasing mitophagy in mouse cardiomyocytes via prohibitin 2, a mitophagy receptor involved in PINK1/Parkin-mediated mitophagy (Du et al., 2024, Wei et al., 2017). Additionally, PKM2 has been found to promote mitophagy during classical swine fever virus infection following the virus increasing host PKM2 levels to reprogramme metabolism toward glycolysis (Liu et al., 2024). We therefore hypothesised that pyruvate kinase, specifically the PKM2 isoform, is a key regulator of HIF1-mediated mitophagy. To address this, we depleted both PKM isoforms from cells, and determined that their catalytic activity is required specifically for initiation of HIF1-mediated mitophagy.

## RESULTS

### Pyruvate kinase is required for HIF1-mediated mitophagy

To investigate the requirement of pyruvate kinase for mitophagy, CRISPR/Cas9 gene editing was used to generate KO cell lines of pyruvate kinase in human-derived ARPE-19 cells. This targeted the *PKM* gene, which is responsible for expressing both PKM1 and PKM2, and therefore resulted in knockout of both isoforms - creating PKM KO cells (Fig. s1A). To determine the requirement of PKM in mitophagy, WT and PKM KO cells were treated with deferiprone (DFP), an iron chelator that stabilises HIF1α to induce mitophagy (Allen et al., 2013), and Bafilomycin A1 (BafA1), an inhibitor of the lysosomal V-ATPase, which blocks lysosomal degradation (Fig. 1A and 1B). Following 24 h treatment with DFP, WT cells displayed a significant reduction in the mitochondrial proteins OMI and COXIV, which was rescued by BafA1 addition - confirming lysosomal degradation of these proteins. In PKM KO cells, no reduction of mitochondrial proteins was observed following DFP treatment, suggesting impaired mitophagy. Next, the *mito*-QC reporter was used to confirm the requirement of PKM for mitophagy. *mito*-QC consists of tandem mCherry-GFP tag attached to the outer mitochondrial membrane, which causes mitochondria to appear yellow under basal conditions but switch to red-only when they are delivered to lysosomes due to the quenching of GFP (Allen et al., 2013). Upon stable expression of *mito*-QC in WT and PKM KO cells, DFP treatment increased the number of mitolysosomes formed in WT cells but resulted in no significant change in PKM KO cells (Fig. 1C and 1D). Together with the western blot data, this confirms that PKM is required for DFP-mediated mitophagy. PKM-dependent mitophagy was also observed in SH-SY5Y neuroblastoma cells (Fig. s1B-E). As an independent and more physiological stimulus of HIF1-dependent mitophagy, we used hypoxia. *mito*-QC ARPE-19 cells were subject to hypoxic conditions of 1% oxygen for 48 h (Fig. 1E and 1F) and, similar to DFP treatment, WT cells had a significant increase in the number of mitolysosomes. In contrast, though mitolysosomes still formed in PKM KO cells, the amount was significantly less than that of WT cells, suggesting hypoxia-induced mitophagy is also impaired following loss of PKM.

**Figure 1.**
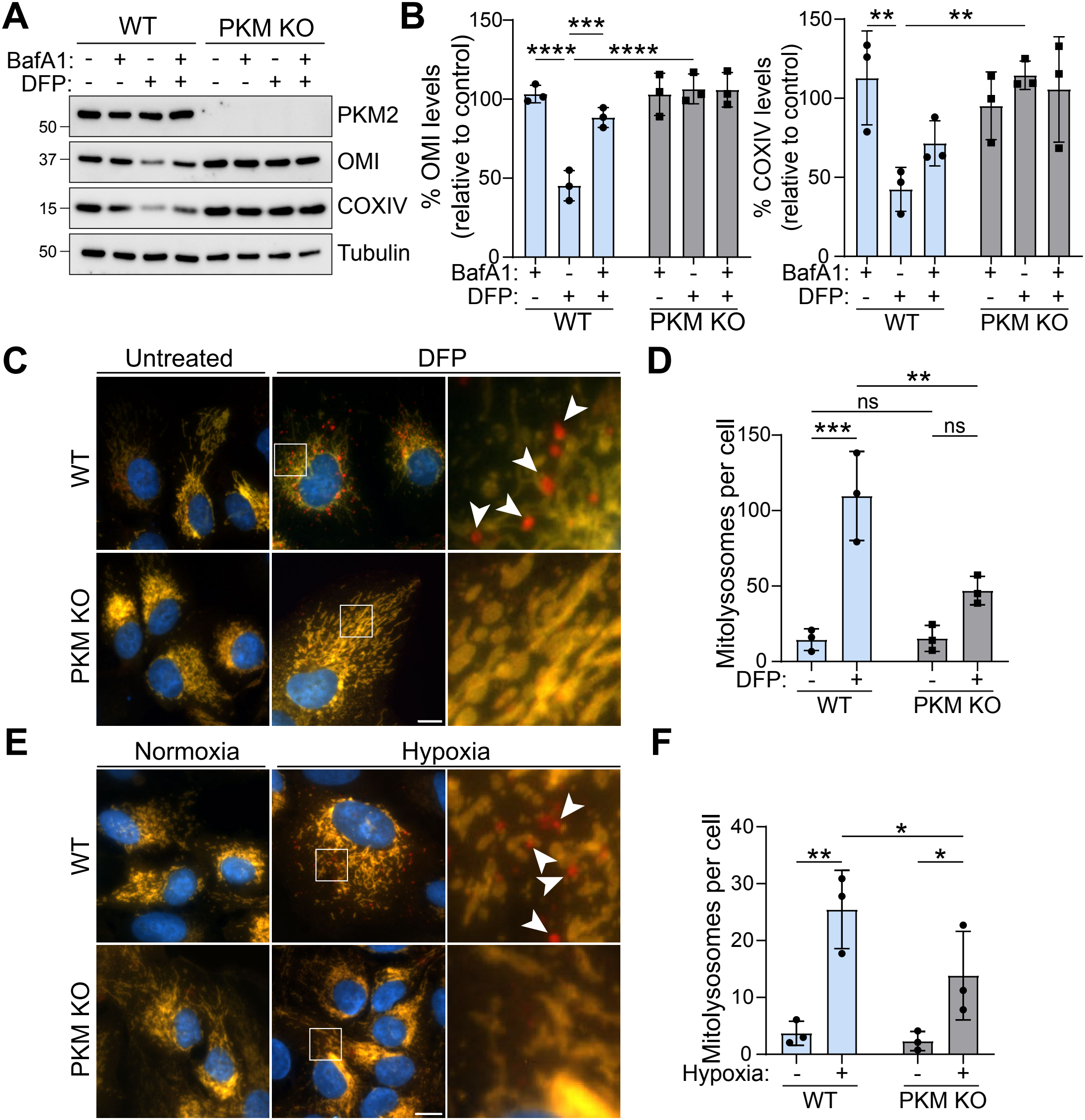
PKM is required for DFP- and hypoxia-mediated mitophagy. **A.** Representative Immunoblot of WT and PKM KO ARPE-19 lysates from cells treated with 1 mM DFP for 24 h and 50 nM BafA1 for the final 16 h. **B.** Quantification of A where mitochondrial proteins OMI and COXIV were normalised to their respective loading controls before percentage of protein remaining after treatment was calculated. Data represent mean (n=3) ± SD**. C.** Representative microscopy images of WT and PKM KO *mito*-QC ARPE-19 cells following 24 h treatment with 1 mM DFP. Arrowheads highlight examples of mitolysosomes. Scale bar = 10 µm. **D.** Quantification of microscopy data (n=3) showing mean number of mitolysosomes per cell ± SD**. E.** Representative microscopy images of WT and PKM KO *mito*-QC ARPE-19 cells following 48 h in 1% O_2_ (hypoxia). Arrowheads highlight examples of mitolysosomes. Scale bar = 10 µm. **F.** Quantification of data shown in C. Shown are means (n=3) ± SD. Statistical analyses: Two-way ANOVA with Tukey’s multiple comparisons post-test. * = p < 0.05, ** = p < 0.01, *** = p < 0.001, **** = p < 0.0001, ns = not significant.

### Loss of PKM2 does not affect depolarisation-induced mitophagy or autophagy in-general

We have shown that PKM is required for mitophagy following DFP or hypoxia but is this true for other mitophagy pathways, such as those stimulated upon mitochondrial depolarisation and damage? To investigate this, CCCP was used to induce mitochondrial depolarisation in *mito*-QC PKM KO cells. To avoid any clonal variation between WT and PKM KO cells, we used KO cells that either re-expressed PKM2 or an empty vector (EV). Following 24 h treatment with CCCP, both PKM KO+PKM2 and PKM KO+EV cells had a significant increase in the percentage of cells undergoing mitophagy (Fig. 2A and 2B). As shown previously, DFP-induced mitophagy was significantly blocked following loss of PKM. The lack of involvement of PKM in depolarisation-induced mitophagy was further supported by the observation that stabilisation of PINK1, or accumulation of its substrate phospho-ubiquitin, was unaltered upon CCCP treatment (Fig. 2C).

**Figure 2.**
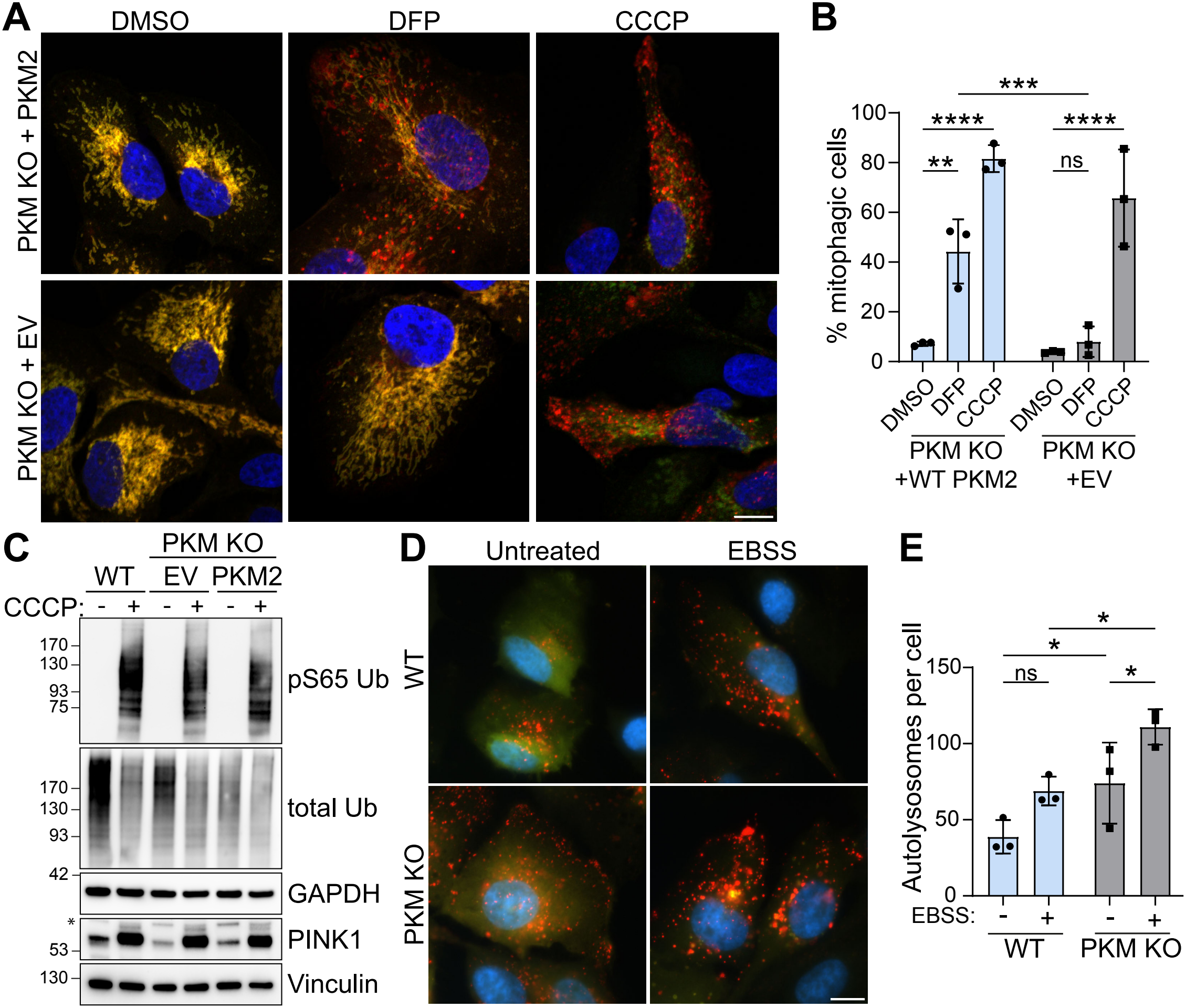
PKM is not required for depolarisation-induced mitophagy or autophagy in general. **A.** Representative microscopy images of PKM KO *mito*-QC ARPE-19 cells stably expressing either PKM2 or an empty vector (EV) following 24 h treatment with either 0.025% DMSO, 1 mM DFP, or 20 µm CCCP. Scale bar = 10 µm. **B.** Percentage of cells undergoing mitophagy in PKM KO ARPE-19 cells stably expressing the *mito*-QC reporter and either PKM2 or EV quantified using flow cytometry analysis treatments as in A. **C.** Immunoblotting of WT, PKM KO + EV, and PKM KO + PKM2 ARPE-19 cells following 24 h treatment with 0.025% DMSO or 20 µm CCCP. **D.** Representative microscopy images of WT and PKM KO ARPE-19 cells stably expressing the *auto-*QC reporter following 4 h EBSS treatment. Red puncta indicate autolysosomes. Scale bar = 10 µm. **E.** Quantification of data represented in D. For all quantifications, data represent means (n=3) ± SD and statistical analyses are two-way ANOVA with Tukey’s multiple comparisons post-test. * = p < 0.05, ** = p < 0.01, *** = p < 0.001, **** = p < 0.0001, ns = not significant.

We also analysed PKM’s role in amino acid starvation-induced autophagy. We first used the *auto*-QC reporter, which is similar to *mito-*QC and consists of a tandem mCherry-GFP tagged LC3B, to allow visualisation of yellow autophagosomes and red autolysosomes. Switching cell media to amino acid-free Earle’s balanced Salt Solution (EBSS), resulted in an increase in the number of autolysosomes in both WT and PKM KO cells, confirming autophagy is not blocked in these cells (Fig. 2D and 2E). This also revealed that PKM KO cells had higher levels of basal autophagy than WT cells. The reason for this is currently unknown but suggests impaired glycolysis results in increased cellular stress. General autophagy signalling, as indicated by monitoring ULK1 phosphorylation at the mTOR site S758, as well as downstream ULK1-mediated phosphorylation of S29 on ATG14, was also intact in PKM KO cells following EBSS incubation of cells (Fig. s2A and S2B). Likewise, lack of an effect on general autophagy was also observed in SH-SY5Y PKM KO cells (Fig. s2C and S2D). Taken together, this suggests that PKM is specifically involved in regulating HIF1-mediated mitophagy and is not a requirement for other mitophagy, or general autophagy, pathways.

### PKM2 requires its kinase activity to regulate mitophagy

The primary function of PK is to mediate the transfer of phosphate from PEP to generate pyruvate and ATP during the final step of glycolysis. We therefore wanted to determine if the kinase activity of PKM is important for its role in mitophagy regulation. One of the most commonly cited mutations to create a kinase-dead mutant of PKM2 is the K367M mutation (Jiang et al., 2014, Yang et al., 2012, Yang et al., 2011). Therefore, WT PKM2 and PKM2 K367M were stably expressed in PKM KO ARPE-19 cells and treated with DFP to test if kinase-dead PKM2 could rescue mitophagy (Fig. s3A and S3B). Following DFP treatment, re-expression of either PKM2 or PKM2 K367M was able to rescue mitophagy, as mitochondrial proteins (OPA1, HSP60, and COXIV) were significantly reduced compared to PKM KO cells. This implied that PKM did not use its kinase activity to regulate mitophagy. To investigate this further, we measured PK activity in cell lysates. KO of PKM dramatically abolished pyruvate kinase activity, but surprisingly, re-expression of either WT PKM2 or PKM2 K367M restored activity to comparable levels (Fig. s3C). This suggests that the K367M mutant retains catalytic activity and therefore no conclusions can be made on kinase activity and mitophagy in this instance.

To reassess if the kinase activity of PKM2 is required for mitophagy, we used an alternate mutation. Lysine 270 is the catalytic lysine residue within the active site of PKM2 and is thought to be important for stabilisation of the pentavalent phosphate transition state during phosphorylation (Bollenbach et al., 1999, Dombrauckas et al., 2005). Mutation of this site to methionine (K270M) has also been previously found to retain less than 5% activity, suggesting this to be an ideal candidate for a kinase-dead mutant of PKM2 (Liu et al., 2020). PK activity assays confirmed that K270M mutation was effective in making PKM2 catalytically-dead as activity levels were comparable to those found in the PKM KO cell lysates (Fig. 3A). Following 24 h DFP treatment, both WT and PKM KO+PKM2 cells showed increased mitophagy, as indicated by mito-QC assay (Fig. 3B and 3C). However, PKM KO, PKM KO+EV, and PKM KO+PKM2 K270M cells did not show any increase in mitolysosome formation following DFP treatment, suggesting mitophagy is blocked and cannot be rescued by kinase-dead PKM2. This was further supported by immunoblotting of mitochondrial proteins OPA1, HASP60 and COXIV (Fig. 3D and 3E), confirming that DFP-induced mitophagy requires PKM2 catalytic activity.

**Figure 3.**
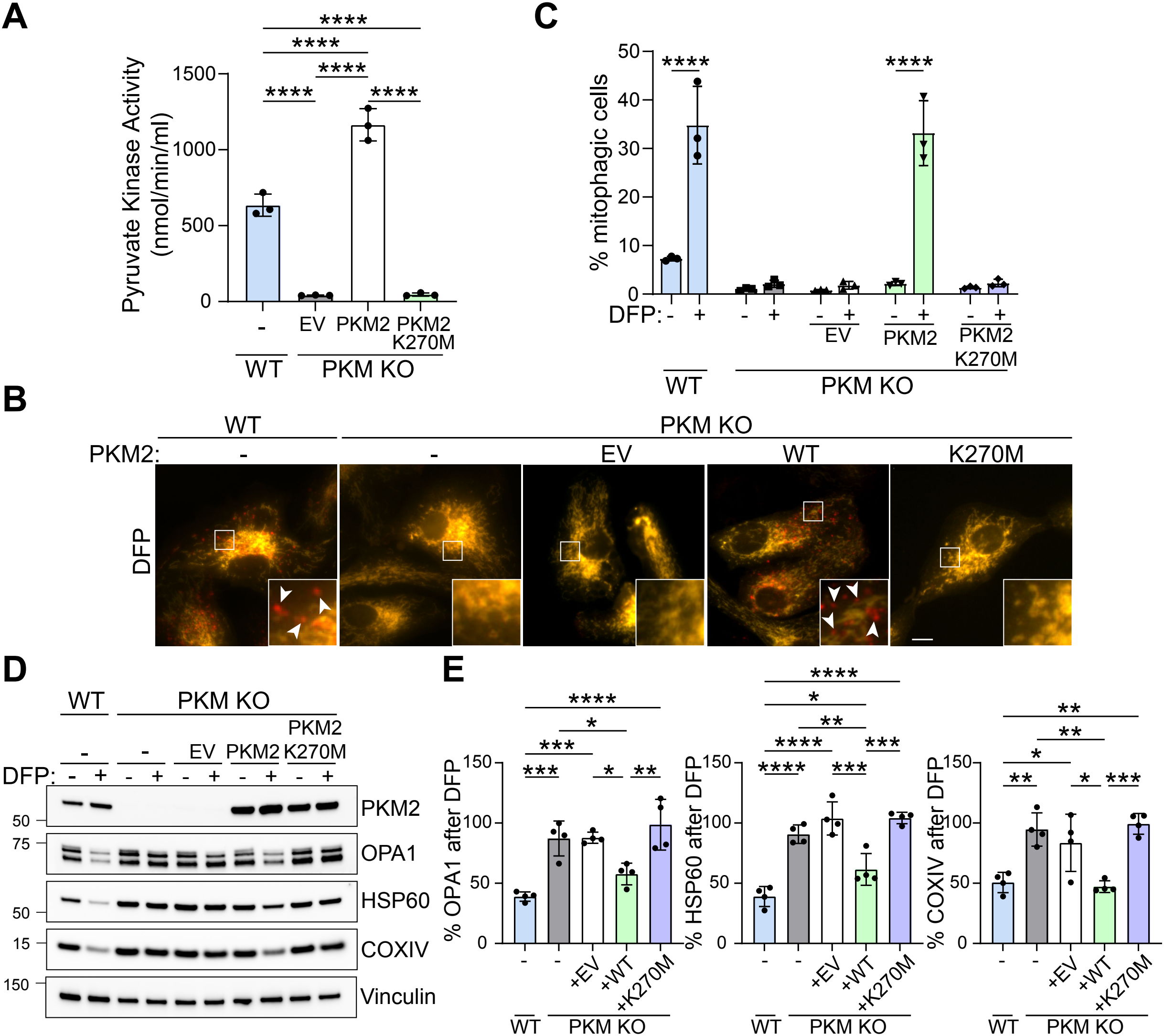
Mitophagy regulation by PKM2 requires its kinase activity. **A.** Pyruvate kinase activity in WT, PKM KO + EV, PKM KO + PKM2, and PKM KO + PKM2 K270M cells from n=3 independent experiments. **B.** Representative microscopy images of WT, PKM KO, and PKM KO *mito*-QC ARPE-19 cells stably expressing empty vector (EV), PKM2, or PKM2 K270M following 24 h 1 mM DFP treatment. Arrowheads highlight examples of mitolysosomes. Scale bar = 10 µm. **C.** Percentage of cells undergoing mitophagy in WT, PKM KO, and PKM KO *mito*-QC ARPE-19 cells stably expressing empty vector (EV), PKM2, or PKM2 K270M following 24 h 1 mM DFP treatment using flow cytometry analysis for n = 3 independent experiments. **D.** Representative Immunoblot of WT, PKM KO, and PKM KO ARPE-19 cells stably expressing empty vector (EV), PKM2, or PKM2 K270M following 24 h 1 mM DFP treatment. **E.** Quantification of D, proteins were normalised to their respective loading control before the percentage of protein remaining after treatment was calculated for n=4 independent experiments. For all experiments, data represent mean ± SD. Statistical analysis: Two-way ANOVA with Tukey’s multiple comparisons post-test. * = p < 0.05, ** = p < 0.01, *** = p < 0.001, **** = p < 0.0001.

The fact that the kinase activity of PKM2 is required suggests that either the generated pyruvate, ATP, or another phospho-substrate (or a combination of these) is important in regulating mitophagy. To investigate if pyruvate production is regulating mitophagy rather than PKM2 itself, and as pyruvate is readily taken up by cells via monocarboxylate transporters in the plasma membrane (Bosshart et al., 2021), growth media was supplemented with pyruvate and treated with DFP to determine if this was sufficient to rescue mitophagy in cells lacking PKM2 (Fig. s3D). In both PKM KO and rescue cells, pyruvate addition had no effect on basal mitophagy. Likewise, addition of pyruvate was unable to restore mitophagy in PKM2 KO cells following stimulation with DFP. Interestingly, in WT PKM2 expressing cells, co-treatment with DFP and pyruvate reduced mitophagy compared to DFP treatment alone, suggesting pyruvate may in fact have an inhibitory effect on mitophagy induction. Therefore, the mitophagy block caused by loss of PKM is not solely due to a reduction in its product pyruvate. However, the level of pyruvate does appear to influence mitophagy induction in WT cells and it is possible that too little, or too much, pyruvate is inhibitory. Further work is needed to determine if this is indeed the case.

### Nuclear PKM2 is not involved in mitophagy regulation

While the primary function of PKM2 is at the final rate-limiting step of glycolysis within the cytosol, many reports have found that PKM2 can localise to the nucleus where it plays a role in the regulation of gene expression and can potentially act as a protein kinase (Gao et al., 2012, Lee et al., 2008, Luo et al., 2011, Yang and Lu, 2015, Yang et al., 2012, Yang et al., 2011). Therefore, it is possible that PKM2 is regulating gene expression within the nucleus in order to regulate mitophagy. This hypothesis was first tested by monitoring PKM2 localisation upon mitophagy induction. Following immunofluorescent staining of PKM2, it primarily appears within the cytoplasm under basal conditions, with no apparent change after mitophagy stimulation with DFP (Fig. 4A). However, using this technique, we could not rule out that a small percentage of PKM2 translocates to the nucleus to regulate gene transcription. We therefore reasoned that forcing PKM2 to the nucleus, via incorporation of a nuclear localisation signal (NLS), or excluding it from the nucleus, via adding a nuclear export signal (NES), could help distinguish nucleus versus cytosolic roles for PKM2 in mitophagy. N-terminal NLS-PKM2 or NES-PKM2 were stably expressed in PKM KO cells and revealed the expected nuclear and cytosolic localisation respectively (Fig. 4B). Mitophagy induction in these cell lines was then investigated using DFP treatment followed by analysis of mitochondrial protein levels (Fig. 4C and 4D) and mito-QC assay (Fig. s4A and S4B). Interestingly, both NES-PKM2 and NLS-PKM2 had significantly reduced levels of mitochondrial proteins compared to PKM KO (transduced with empty vector (+EV)) following DFP treatment. This suggests that localisation of PKM2 does not affect its ability to regulate mitophagy.

**Figure 4.**
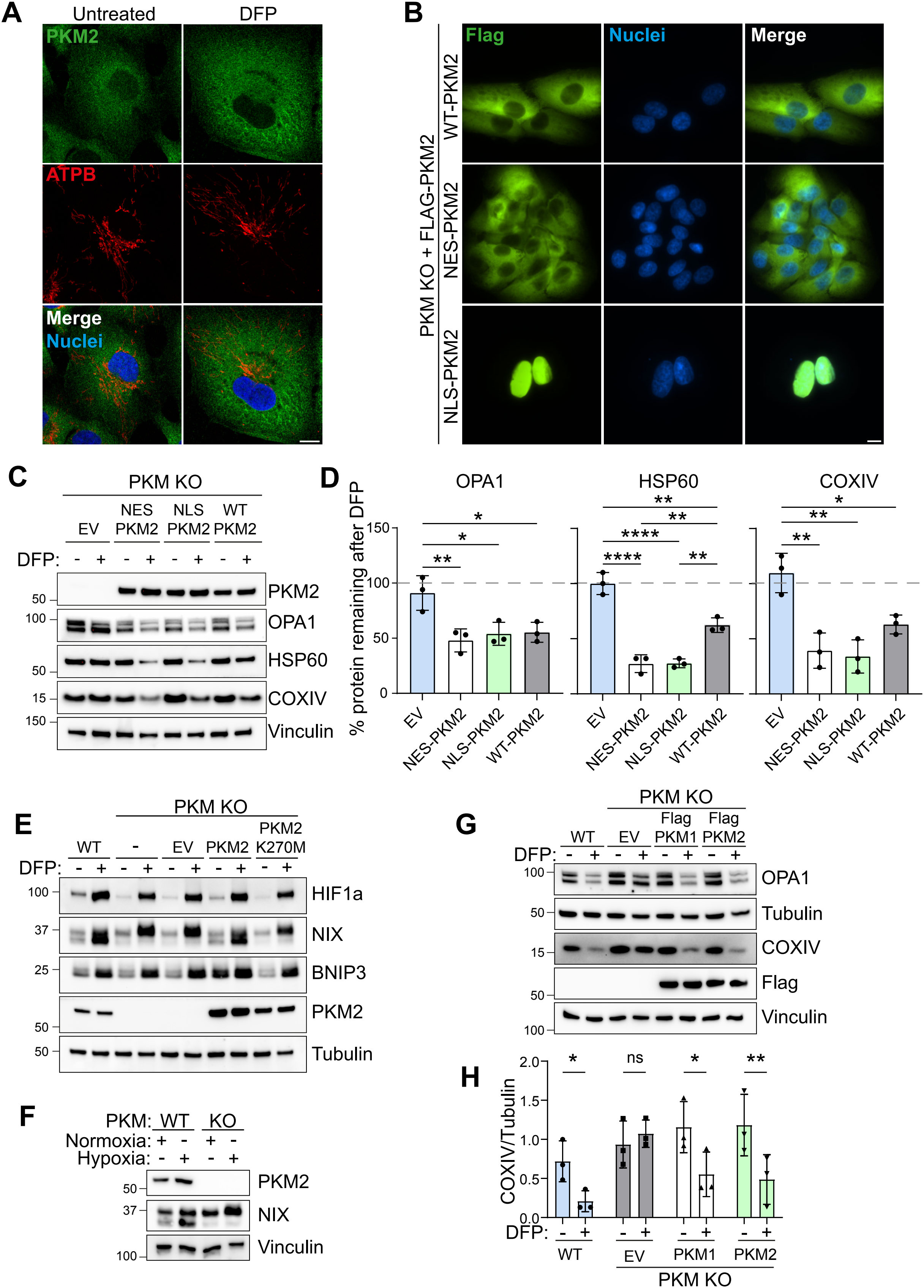
Mitophagy does not require the nuclear activity of PKM2. **A.** Representative immunofluorescence images of ARPE-19 cells treated with 1 mM DFP for 24 h stained with anti-PKM2 (green), anti-ATPB (mitochondria, red), and hoescht (nuclei, blue). Scale bar = 10 µm. **B.** Representative immunofluorescence images of PKM KO ARPE-19 cells stably expressing FLAG-tagged PKM2, or PKM2 with a nuclear export signal (NES), or nuclear localisation signal (NLS) stained with Flag (green) and hoescht (blue). Scale bar = 10 µm. **C.** Immunoblotting of PKM KO ARPE-19 cells stably expressing empty vector (EV), PKM2, or PKM2 tagged with a nuclear export signal (NES) or nuclear localisation signal (NLS) following 24 h treatment with 1 mM DFP. **D.** Quantification of C where proteins were normalised to their respective loading controls before determining the percentage remaining following treatment. **E.** Immunoblotting of WT, PKM KO, and PKM KO ARPE-19 cells stably expressing EV, PKM2, or PKM2 K270M following 24 h treatment with 1 mM DFP. **F.** Immunoblotting of WT and PKM KO ARPE-19 following 48 h treatment with 1% O_2_. **G.** Immunoblotting of WT and PKM KO ARPE-19 cells stably expressing Flag-EV, Flag-PKM1, or Flag-PKM2 following treatment with 1 mM DFP for 24 h. **H.** Quantification of G where proteins are normalised to their respective loading controls. All quantifications: data represent means (n = 3) ± SD. Statistical analyses: two-way ANOVA with Tukey’s multiple comparisons post-test. * = p < 0.05, ** = p < 0.01, *** = p < 0.001, **** = p < 0.0001, ns = not significant.

As DFP/HIF1-mediated mitophagy is transcriptionally driven, we further looked at HIF1α, as well as its transcriptional targets BNIP3 and NIX (Fig. 4E). Following DFP treatment, stabilisation of HIF1α and levels of NIX and BNIP3 remained consistent, regardless of PKM status, suggesting PKM is not regulating mitophagy via HIF1-mediated transcription. However, there was a clear change in the staining pattern of NIX via immunoblotting. Notably, there was a reduced amount of a faster moving NIX band in the absence of PKM2 protein or activity. This mobility shift was not specific to DFP treatment as a similar NIX staining pattern was also observed upon hypoxia (Fig. 4F). This implies a change in NIX post translational modification, which is discussed further below.

In contrast to PKM2, PKM1 exists solely as a tetramer and is believed to lack nuclear and protein kinase functions (Israelsen and Vander Heiden, 2015, Luo et al., 2011, Yang et al., 2012, Yang et al., 2011). Given that our PKM KO lacks both PKM1 and PKM2 expression, we wanted to confirm that mitophagy is not being regulated by PKM2/nuclear specific function, by re-expressing PKM1. Flag-PKM1 and Flag-PKM2 were re-expressed in PKM KO ARPE-19 cells and mitophagy was induced by DFP. We found that re-introduction of PKM1 also rescued mitophagy, to a level comparable of that observed by re-expression of PKM2 (Fig. 4G and 4H). Likewise, PKM1 re-expression in PKM KO SH-SY5Y cells was also able to restore DFP-induced mitophagy (Fig. s4C and 4D). Overall, this indicates that mitophagy is not specifically regulated by PKM2, but rather PK activity itself.

### Pyruvate kinase is regulating mitophagy initiation

PKM activity is required for DFP-induced mitophagy; however, the stage at which PKM regulates this pathway remains unclear. To address this, we examined the ULK1 complex, which is considered the most upstream autophagy signalling complex and upon autophagy and mitophagy induction (Zachari and Ganley, 2017). As ULK1 forms punctate structures that mark the site of the phagophore, we treated WT and PKM KO cells with either mitophagy-inducing DFP, or starvation-autophagy inducing EBSS and assessed ULK1 puncta formation by immunofluorescence (Fig. 5A and 5B). In WT cells, both DFP and EBSS treatment increased the number of ULK1 puncta, consistent with enhanced autophagy initiation. In contrast, PKM KO cells exhibited a significant reduction in ULK1 puncta following DFP treatment. Notably, loss of PKM had no effect on ULK1 puncta formation in response to EBSS. These findings indicate that PKM specifically regulates mitophagy at an early initiation step rather than broadly affecting autophagy. Consistent results were obtained when analysing WIPI2 puncta, another phagophore marker (Fig. 5C and 5D), further supporting the conclusion that PKM loss impairs mitophagy initiation without affecting bulk autophagy.

**Figure 5.**
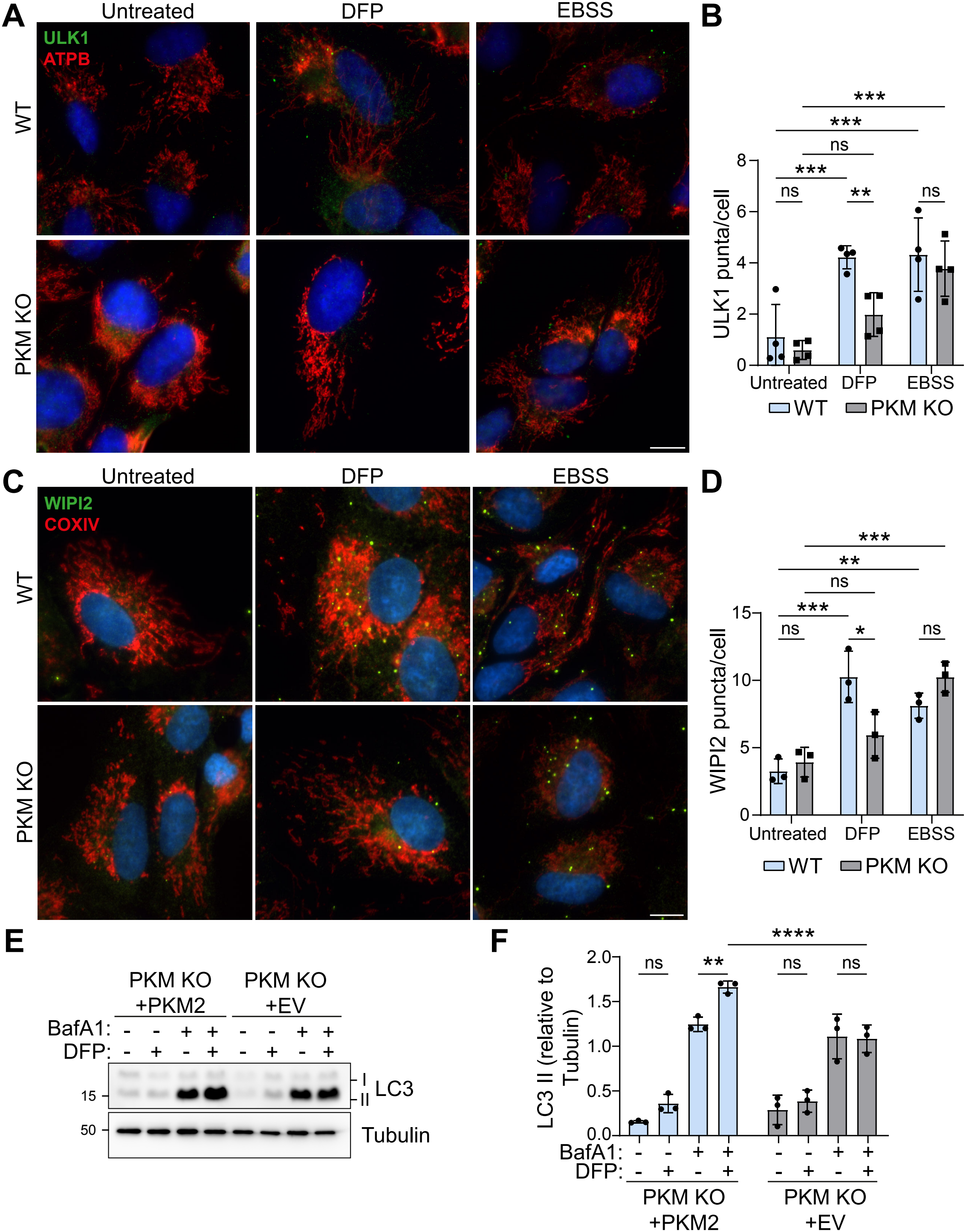
PKM regulates mitophagy initiation. **A.** Representative immunofluorescence images of WT and PKM KO ARPE-19 cells stained with anti-ULK1 (green), anti-ATPB (mitochondria, red), and hoescht (nucleus, blue) following treatment with 1 mM DFP for 24 h or 4 h EBSS. Scale bar = 10 µm. **B.** Quantification of A showing the number of ULK1 puncta per cell from n = 4 independent experiments. **C.** Representative immunofluorescence images of WT and PKM KO ARPE-19 cells stained with anti-WIPI2 (green), anti-ATPB (mitochondria, red), and hoescht (nucleus, blue) following treatment with 1 mM DFP for 24 h or 4 h EBSS. Scale bar = 10 µm. **D.** Quantification of C inducating the number of WIPI2 puncta per cell from n = 3 independent experiments. **E.** Immunoblotting of PKM KO + PKM2 and PKM KO + empty vector (EV) ARPE-19 cells treated with 1 mM DFP for 24 h and 50 nM BafA1 for the final 4 h. **F.** Quantification of E where LC3 II was normalised to the loading control from n = 3 independent experiment. For all ll quantifications, data represent means ± SD. Statistical analyses: two-way ANOVA with Tukey’s multiple comparisons post-test. * = p < 0.05, ** = p < 0.01, *** = p < 0.001, **** = p < 0.0001, ns = not significant.

To determine whether later stages of the pathway were also affected, we examined LC3 processing in the presence of Bafilomycin A1, which blocks lysosomal degradation. Bafilomycin A1 treatment resulted in LC3-II accumulation in PKM KO cells irrespective of PKM2 re-expression, confirming that basal autophagic flux remained intact. However, DFP treatment caused a further increase in LC3-II levels only in cells re-expressing WT PKM2 and not in PKM KO cells lacking PKM2 (Fig. 5E and 5F). Together, these data demonstrate that PKM is specifically required for DFP-induced mitophagy but is dispensable for general autophagy. Collectively, our findings indicate that pyruvate kinase regulates HIF1-mediated mitophagy at an early stage of the pathway, acting at (or upstream of) mitophagy initiation.

### AMPK activity modulates mitophagy in the absence of PKM

We recently found that AMPK activation can inhibit NIX/BNIP3-dependent mitophagy, in part via phosphorylation of ULK1 (Longo et al., 2024). Therefore, we investigated if AMPK phosphorylation of ULK1 was increased in the absence of PKM, which could potentially help explain the block in mitophagy initiation (Fig. 6A and 6B). A key site in regulating the inhibition of ULK1 is Serine 556 (Kazyken et al., 2024, Longo et al., 2024, Park et al., 2023) and both PKM KO and PKM KO+PKM2 K270M lines showed significantly increased levels compared to WT cells, suggesting AMPK activity is enhanced when PKM is disrupted. There was also a change in ULK1 levels occurring, with more ULK1 present in PKM KO and PKM KO+PKM2 K270M cells, (Fig. 6A and 6B). This could suggest there is increased stability of ULK1 within these cell lines, which has also been observed upon AMPK-mediated inhibition of ULK1 (Longo et al., 2024, Park et al., 2023).

**Figure 6.**
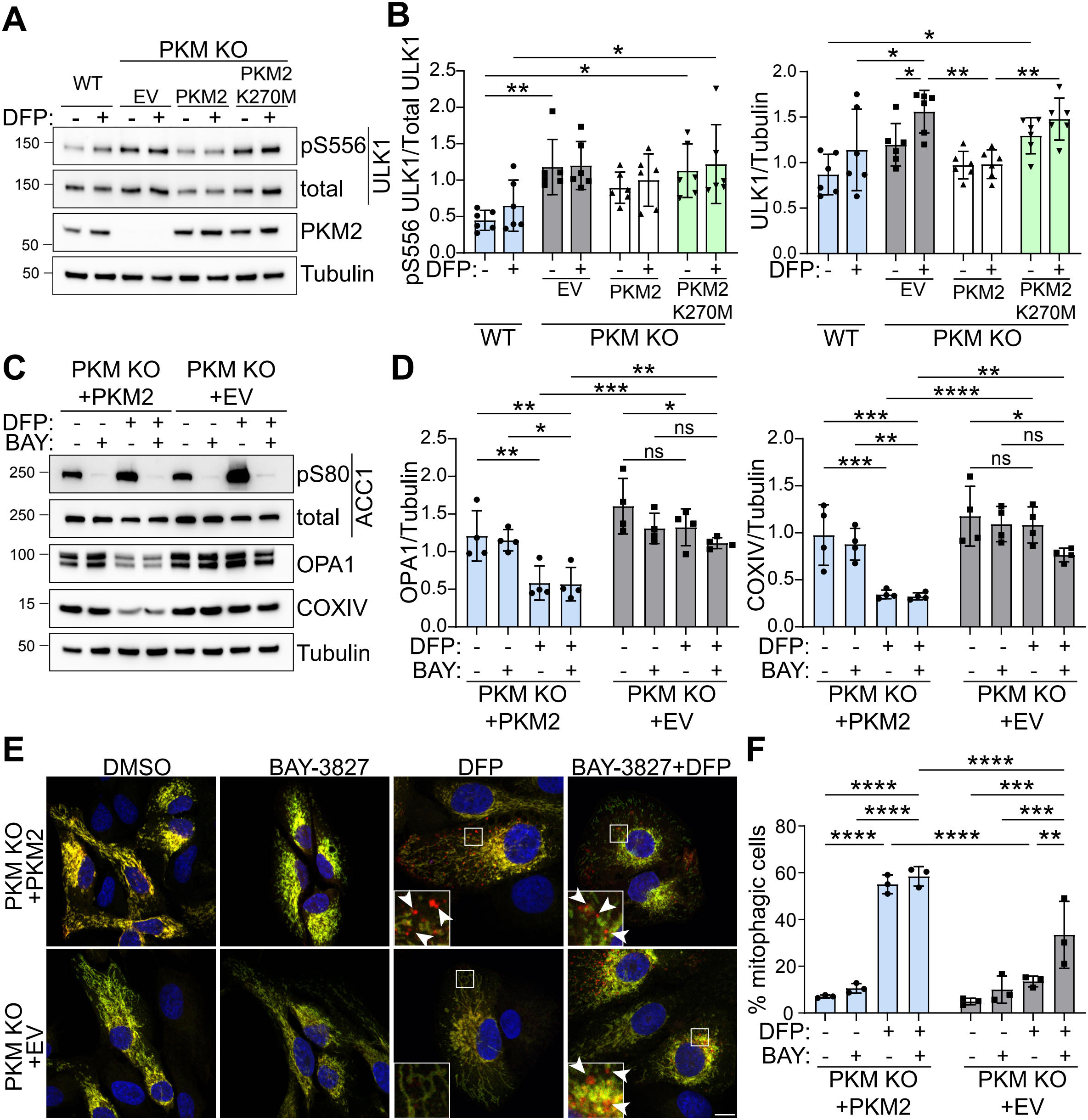
AMPK negatively regulates mitophagy following loss of PKM. **A.** Immunoblotting of WT, PKM KO ARPE-19 cells stably expressing empty vector (EV), PKM2, or PKM2 K270M following 24 h treatment with 1 mM DFP. **B.** Quantification of A where proteins were normalised to their respective loading controls from n = 6 independent experiments. **C.** Immunoblotting of indicated PKM KO ARPE-19 cells following 24 h treatment with 0.01% DMSO, 1 mM DFP, and 5 µM BAY-3827. **D.** Quantification of C where proteins were normalised to their respective loading controls from n = 4 independent experiments. **E.** Representative microscopy images of PKM KO + PKM2 and PKM KO + EV *mito*-QC ARPE-19 cells following 24 h treatment with 0.01% DMSO, 1 mM DFP, and 5 µM BAY-3827. Arrowheads highlight examples of mitolysosomes. Scale bar = 10 µm. **F.** Percentage of cells undergoing mitophagy analysed by flow cytometry in PKM KO + PKM2 and PKM KO + EV *mito*-QC ARPE-19 cells following 24 h treatment with 0.01% DMSO, 1 mM DFP, and 5 µM BAY-3827 (n = 3). All quantifications: data represent means ± SD. Statistical analyses: two-way ANOVA with Tukey’s multiple comparisons post-test. * = p < 0.05, ** = p < 0.01, *** = p < 0.001, **** = p < 0.0001, ns = not significant.

In line with our recent work, if enhanced AMPK activity impairs mitophagy, then inhibition of AMPK under these conditions could rescue the PKM-mediated mitophagy block. To test this, we treated our cells with the AMPK inhibitor BAY-3827 (Lemos et al., 2021) (Fig. 6C and 6D). Following treatment of PKM KO and PKM2 re-expressing cells with BAY-3827, phosphorylation at serine 80 of known AMPK substrate ACC was significantly reduced, confirming that AMPK is inhibited. To investigate mitophagy, the levels of mitochondrial proteins OPA1 and COXIV were analysed (Fig. 6C and 6D). However, in PKM KO cells, though mitophagy was significantly reduced in all cases, there was a slight increase in turnover of both OPA1 and COXIV following co-treatment with BAY-3827. This suggests that inhibition of AMPK can partially rescue mitophagy upon loss of PKM2. To investigate this further we used the more sensitive mito-QC reporter (Fig. 6E and 6F). As with the western blot data, PKM2 expressing cells did not show increased mitophagy following co-treatment of DFP and BAY-3827. Importantly, while loss of PKM blocked mitophagy as previously shown, addition of BAY-3827 to these cells did result in increased DFP-induced mitophagy, albeit lower than that observed in WT PKM2 expressing cells. This confirms that enhanced AMPK activity is in part responsible for the block in mitophagy exhibited by loss of PKM2. This could be reflective of AMPK trying to mitigate an energy crisis upon mitophagy stimulation in the presence of impaired glycolysis.

### NIX is phosphorylated in an AMPK-dependent manner

As noted previously, in lysates from PKM KO cells, NIX displayed altered mobility in SDS-PAGE immunoblotting (Fig. 4E and 4F), which is indicative of phosphorylation. As we have identified AMPK to be a regulator of the mitophagy block exhibited in cells following PKM loss, we wanted to investigate whether AMPK had a role in regulating NIX. We therefore treated WT cells, as well as cells lacking the two a catalytic subunits of AMPK (AMPKa1/2 DKO, (Longo et al., 2024)) with either MK-8722, an AMPK activator (Myers et al., 2017), or the BAY-3827 AMPK inhibitor (Fig. 7A and 7B). As can be seen, activation of AMPK with MK-8722 resulted in increased substrate phosphorylation (at serine 80 of ACC1), as well as a loss of the lower band and increase in the upper band of NIX. These events were abolished when AMPK activation occurred in the presence of BAY-3827. Importantly, the NIX upper band was greatly diminished in AMPKa1/2 DKO cells, which was no longer increased by MK-8722. This suggests that NIX is phosphorylated in an AMPK-dependent manner. Likewise, the higher molecular weight NIX band observed in PKM KO cells was completely converted to the lower faster migrating form following BAY-3827 treatment (Fig. s7A).

**Figure 7.**
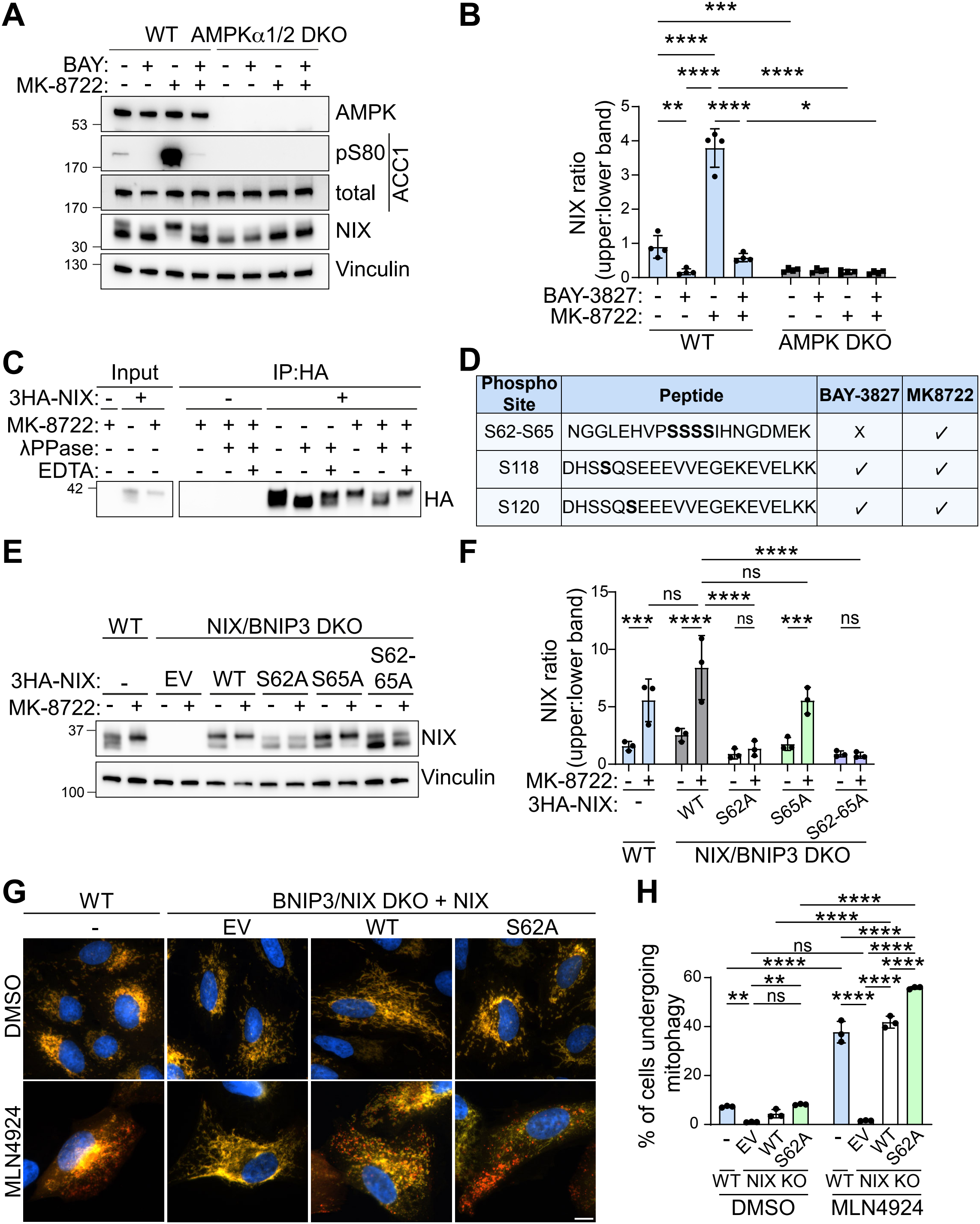
AMPK-mediated phosphorylation of NIX negatively regulates mitophagy. **A.** Immunoblotting of WT and AMPK α1/α2 DKO ARPE-19 cell lysates following 24 h treatment with 0.01% DMSO, 5 µM BAY-3827, and 10 µM MK-8722. **B.** Quantification of A where NIX is shown as a ratio of the slower/upper band vs the faster/lower band for n= 4 independent experiments. **C.** Immunoprecipitation of 3xHA-tagged NIX from WT ARPE-19 cells expressing 3xHA-NIX following 24 h treatment with 10 µM MK-8722. A phosphatase assay was then performed using λ-phosphatase and EDTA (phosphatase inhibitor). **D.** Table displaying phospho sites on Flag-NIX expressed in NIX KO ARPE-19 cells identified via mass spectrometry following 24 h treatment with 5 µM BAY-3827 and 10 µM MK-8722. **E.** Immunoblotting of WT and NIX/BNIP3 DKO ARPE-19 cells expressing Flag-NIX, Flag-NIX S62A, Flag-NIX S65A, or Flag-NIX S62-65A following 24 h treatment with 10 µM MK-8722. **F.** Quantification of E where NIX is shown as a ratio of the slower/upper band vs the faster/lower band for n = 3 independent experiments. **G.** Representative microscopy images of WT and BNIP3/NIX DKO *mito*-QC ARPE-19 cells expressing empty vector (EV), Flag-NIX, or Flag-NIX S62A following 24 h treatment with 0.01% DMSO or 1 µM MLN4924. Scale bar = 10 µm. **H.** Percentage of cells undergoing mitophagy analysed by flow cytometry in WT and BNIP3/NIX DKO *mito*-QC cells stably expressing empty vector (EV), Flag-NIX, or Flag-NIX S62A following 24 h treatment with 0.01% DMSO or 1 µM MLN4924 for n = 3 independent experiments. All quantifications: data represent means ± SD. Statistical analyses: two-way ANOVA with Tukey’s multiple comparisons post-test. * = p < 0.05, ** = p < 0.01, *** = p < 0.001, **** = p < 0.0001, ns = not significant.

To determine if NIX is phosphorylated in an AMPK-dependent manner, we expressed HA tagged NIX in cells, immunoprecipitated this and treated with λ-phosphatase (Fig. 7C). This resulted in a clear loss of the NIX upper band, which was lost when inhibiting λ-phosphatase with EDTA. This shift was more striking when cells were treated with MK-8722 prior to lysis and immunoprecipitation, as λ-phosphatase resulted in an almost complete downshift of NIX upper band to lower band. This confirms that the NIX upper band is an AMPK-mediated phosphorylated form of NIX. We next wanted to identify the phosphorylation sites present on NIX. Using mass spectrometry (MS), we identified a run of four serines (S62-65), which contained a single phosphorylation site that was increased in the presence of MK-8722 and reduced by BAY-3827 treatment (Fig. 7D). Unfortunately, the MS data was insufficient to determine which one of these four sites was phosphorylated. However, as S62 and S65 both lay in weak AMPK phosphorylation consensus sequences (Dale et al., 1995), we mutated these to alanine (S62A and S65A) to prevent potential phosphorylation at these sites, along with a mutant with all four serines mutated (S62-65A). These mutants were expressed in NIX/BNIP3 DKO cells (Bishnu et al., 2026) and treated with MK-8722 to determine if an upward band shift of NIX could still be seen (Fig. 7E and 7F). Only WT and S65A NIX showed an increase in the upper:lower NIX band ratio following AMPK activation. Therefore, serine 65 is unlikely to be the site of AMPK-dependent phosphorylation. In contrast, cells expressing either NIX S62A or NIX S62-65A had no upward band shift following MK-8722 treatment. As the pattern of NIX banding was the same for both the single and quadruple serine mutants, we take this to mean that serine 62 is likely the main site for AMPK-mediated NIX phosphorylation.

### AMPK-mediated phosphorylation of NIX negatively regulates mitophagy

As we see increased phosphorylation of NIX in cells lacking PKM, where mitophagy is blocked, we hypothesised that phosphorylation is negatively regulating mitophagy. To investigate this, we used BNIP3/NIX DKO cells re-expressing either WT NIX or NIX S62A and treated with MLN4924 to induce mitophagy. MLN4924, an inhibitor of Cullin RING E3 ubiquitin ligase (CRL) neddylation (Soucy et al., 2009), induces NIX/BNIP3-dependent mitophagy by two mechanisms. Firstly, by inhibiting the Von Hippel-Lindau CRL that normally ubiquitylates and downregulates HIF1-mediated mitophagy; and secondly, by inhibiting the FBXL4 CRL that ubiquitylates NIX and BNIP3 leading to their proteasomal turnover (Ganley and Simonsen, 2022, Martens and Ganley, 2026). We therefore reasoned that this would be an ideal stimulus to test the role of AMPK-dependent NIX phosphorylation in NIX-dependent mitophagy. Using immunoblotting to look at mitochondrial protein levels, we found that while NIX S62A was expressed at slightly lower levels than WT NIX, the degree of mitophagy was similar (Fig. s7B). This implies that loss of NIX phosphorylation does not majorly impact mitophagy. To confirm this, we used the *mito*-QC reporter as a more sensitive approach to measure mitophagy (Fig. 7G-H). Interestingly, we found a small but significant increase in mitophagy in the NIX S62A expressing cells, which is in line with our hypothesis that AMPK-mediated phosphorylation of NIX is negatively regulating mitophagy.

## DISCUSSION

Metabolic reprogramming and mitochondrial remodelling are tightly coupled during development, differentiation and adaptation to hypoxia, yet the molecular mechanisms linking these processes remain poorly understood. Here we identify pyruvate kinase as a key regulator of HIF1-dependent mitophagy. Loss of PKM selectively impaired NIX/BNIP3-mediated mitophagy induced by DFP or hypoxia, while leaving depolarisation-induced mitophagy and starvation-induced autophagy intact. Mechanistically, pyruvate kinase activity was required for recruitment of the ULK1 complex and mitophagy initiation, demonstrating that PK acts at an early stage of the pathway. We further show that disruption of PK activity results in increased AMPK signalling, enhanced inhibitory phosphorylation of ULK1, and increased phosphorylation of NIX. Pharmacological inhibition of AMPK partially restored mitophagy in PK-deficient cells, while mutation of a newly identified AMPK-dependent phosphorylation site on NIX modestly enhanced mitophagy. Together, these findings establish pyruvate kinase as an important metabolic regulator that coordinates mitochondrial turnover with cellular energy status.

Our findings provide mechanistic insight into the long-appreciated relationship between glycolytic metabolism and HIF1-mediated mitophagy. Previous studies demonstrated that forcing cells to rely on oxidative phosphorylation by culturing them in galactose suppresses mitophagy induced by hypoxia or HIF1 activation (Allen et al., 2013, MacVicar and Lane, 2014, Van Laar et al., 2011). Likewise, developmental transitions that involve metabolic rewiring towards glycolysis frequently coincide with extensive NIX/BNIP3-dependent mitochondrial clearance (Esteban-Martinez et al., 2017, Ordureau et al., 2021, Zhao et al., 2020). However, whether glycolysis itself actively regulates mitophagy or simply accompanies these transitions has remained unclear. Our data support the former model by demonstrating that disruption of a single glycolytic enzyme is sufficient to selectively block HIF1-mediated mitophagy without altering expression of HIF1α, BNIP3 or NIX. These observations suggest that glycolytic activity is not merely permissive for mitochondrial turnover but instead forms part of the regulatory machinery controlling mitophagy initiation.

Although our initial hypothesis centred on PKM2 because of its reported nuclear functions and ability to co-activate HIF1-dependent transcription (Luo et al., 2011), several observations argue against this mechanism. First, HIF1 stabilisation and induction of BNIP3 and NIX were unaffected by PK loss. Second, forcing PKM2 into or out of the nucleus had little effect on its ability to rescue mitophagy. Finally, PKM1, which lacks the reported non-nuclear functions attributed to PKM2, restored mitophagy as efficiently as PKM2. Instead, our data demonstrate that catalytic activity is the critical determinant. The inability of the catalytically inactive PKM2 K270M mutant to rescue mitophagy, together with rescue by either PKM isoform, strongly supports a model in which pyruvate kinase regulates mitophagy through its metabolic function rather than through isoform-specific signalling activities.

Exactly which metabolic consequence of pyruvate kinase activity is responsible remains unclear. Supplementation with exogenous pyruvate failed to restore mitophagy in PK-deficient cells, suggesting that reduced pyruvate production alone is insufficient to explain the phenotype. Indeed, excess pyruvate impaired mitophagy even in WT cells, raising the possibility that pyruvate itself contributes to feedback regulation of mitochondrial turnover. Alternatively, pyruvate kinase activity may influence mitophagy through maintenance of glycolytic ATP production, phosphoenolpyruvate abundance, cellular redox balance or broader glycolytic flux. Since pyruvate kinase catalyses the terminal ATP-generating step of glycolysis, its disruption is expected to alter multiple aspects of cellular metabolism simultaneously. Future metabolomic analyses combined with isotope tracing should help distinguish which metabolic changes are most directly responsible for regulating mitophagy.

It is perhaps unsurprising that such a disruption will lead to activation of energy-stress sensing AMPK, which we have previously found to selectively inhibit BNIP3/NIX-dependent mitophagy (Bishnu et al., 2026, Longo et al., 2024). Here we show that loss of pyruvate kinase increases AMPK activity and ULK1 phosphorylation at Ser556, while pharmacological inhibition of AMPK partially restores mitophagy. These observations suggest that impaired glycolysis activates an energy stress response that limits mitochondrial removal. However, AMPK activation is only partially responsible for the observed PKM-mediated mitophagy block, indicating that other consequences of PKM loss are also likely to contribute.

Our identification of a putative AMPK-dependent phosphorylation site on NIX further expands this regulatory model. We demonstrate that AMPK activation promotes phosphorylation of NIX at Ser62 and that this modification correlates with reduced mitophagy. Although mutation of Ser62 only modestly enhanced mitochondrial clearance, this is perhaps unsurprising given the extensive multisite regulation already described for NIX. Previous studies have shown that phosphorylation within the LC3-interacting region enhances ATG8 binding, while phosphorylation at additional residues regulates receptor activation/dimerisation and mitophagy efficiency (Marinkovic et al., 2021, Rogov et al., 2017). Our findings therefore add Ser62 as a further phosphorylation event that appears to fine-tune receptor activity. Whether AMPK phosphorylates NIX directly or acts through an intermediate kinase remains an important question for future work, as does determining how Ser62 phosphorylation influences NIX interactions with the autophagy machinery.

In summary, we identify pyruvate kinase as a previously unrecognised regulator of HIF1-dependent mitophagy. Rather than acting through the transcriptional functions uniquely attributed to PKM2, pyruvate kinase catalytic activity couples glycolytic metabolism with mitophagy initiation. We propose a model in which reduced pyruvate kinase activity can negatively influence HIF1-dependent mitophagy by multiple mechanisms, including activation of AMPK. The latter resulting in inhibitory phosphorylation of ULK1 together with phosphorylation of NIX (and potentially BNIP3), thereby restricting this mitophagy pathway when glycolytic capacity is compromised. These findings establish a direct mechanistic connection between cellular metabolism and mitochondrial turnover and provide a framework for understanding how metabolic state governs selective mitochondrial clearance during physiology and disease.

## MATERIALS AND METHODS

### Antibodies and Chemicals

Primary antibodies for immunoblotting (IB) or immunofluorescence (IF) were used as follows: anti-ACC (Cell Signalling Technology, 3662S, Rabbit, 1:1000 for IB), anti-ACC phospho Ser80 (Cell Signalling Technology, 11818S, Rabbit, 1:1000 for IB), anti-ATG14 (Cell Signalling Technology, 96752, Rabbit, 1:1000 for IB), anti-ATG14 phospho Ser29 (Cell Signalling Technology, 92340, Rabbit, 1:1000 for IB), anti-ATPB (Abcam, Ab14730, Mouse, 1:500 for IF), anti-BNIP3 (Cell Signalling Technology, 44060S, Rabbit, 1:1000 for IB), anti-COXIV (Cell Signalling Technology, 4850S, Rabbit, 1:2000 for IB, 1:500 for IF), anti-FIP200 (Proteintech, 17250-1-AP, Rabbit, 1:1000 for IB), anti-Flag (Merck, F1804, Mouse, 1:1000 for IB, 1:1000 for IF), anti-GAPDH (Proteintech, 60004-1-1g, Mouse, 1:10000 for IB), anti-HIF1α (R&D System, MAB1536, Mouse, 1:1000 for IB), anti-HSP60 (Cell Signalling Technology, 4870S, Rabbit, 1:2000 for IB), anti-LC3A/B (Cell Signalling Technology, 4108S, Rabbit, 1:2000 for IB), anti-NIX (Cell Signalling Technology, 12396S, Rabbit, 1:2000 for IB), anti-OMI/HTRA2 (MRC PPU Reagents & Services, University of Dundee, S802C, Sheep, 1:1000), anti-OPA1 (BD Biosciences, 612606, Mouse, 1:2000 for IB), anti-PINK1 (Cell Signalling Technology, 6946T, Rabbit, 1:1000 for IB), anti-Pyruvate kinase (Millipore, ABS245, Rabbit, 1:50000 for IB), anti-PKM2 (Cell Signalling Technology, 4053, Rabbit, 1:20000 for IB, 1:5000 for IF), anti-α-Tubulin (Proteintech, 6603-1-1g, Mouse, 1:40000 for IB), anti-Ubiquitin/FK2 (Enzo, BML-PW8810, Mouse, 1:1000 for IB), anti-Ubiquitin phospho Ser65 (Cell Signalling Technology, 70973S, Rabbit, 1:1000 for IB), anti-ULK1 (Cell Signalling Technology, 8054S, Rabbit, 1:1000 for IB, 1:200 for IF), anti-ULK1 phospho Ser556 (Cell Signalling Technology, 5869S, Rabbit, 1:1000 for IB), anti-ULK1 phospho Ser758 (Cell Signalling Technology, 6888S, Rabbit, 1:1000 for IB), anti-Vinculin (Abcam, ab129002, Rabbit, 1:10000 for IB), anti-WIPI2 (Biorad, MCA 5780 GA, Mouse, 1:500 for IF).

Secondary antibodies for IB were used as follows: anti-mouse HRP (Thermo Scientific, 31430, Goat, 1:2000), anti-rabbit HRP (Thermo Scientific, 31460, Goat, 1:2000), anti-sheep HRP (Thermo Scientific, A16041, Donkey, 1:2000). Secondary antibodies for IF were used as follows: anti-rabbit Alexa Fluor 488 (Thermo Scientific, A-11008, Goat, 1:500), anti-rabbit Alexa Fluor 594 (Thermo Scientific, A-11012, Goat, 1:500), anti-mouse Alexa Fluor 488 (Thermo Scientific, A-21121, goat, 1:500), anti-mouse Alexa Fluor 594 (Thermo Scientific, A-11005, goat, 1:500).

Deferiprone/3-Hydroxy-1,2-dimethyl-4(1*H*)-pyridone (DFP, Merck), Bafilomycin A1 (Enzo), carbonyl cyanide m-chlorophenyl hydrazone (CCCP, Merck), Earle’s Balanced Salt Solution (EBSS, GIBCO), BAY-3827 (MRC PPU Reagents & Services), MK-8722 (Selleck Chemicals), MLN4924 (Merck), Hoescht 33342 (Thermo).

### DNA Constructs

All plasmids used in this study were generated by MRC PPU Reagents & Services, University of Dundee and are available at the following address https://mrcppureagents.dundee.ac.uk. *mito*-QC (DU40799), *auto*-QC (DU35107), Flag pQCXIP (DU65111), Flag-PKM2 pQCXIP (DU47718), Flag-PKM2 K367M pQCXIP (DU47834), Flag-PKM2 K270M pQCXIP (DU71662), Flag-PKM1 pQCXIP (DU55070), NES-Flag-PKM2 pQCXIP (DU71388), NLS-Flag-PKM2 (DU71380), 3xHA-NIX pBabe (DU71876), Flag-NIX pBabe (DU49760), Flag-NIX S65A (DU7960), and Flag-NIX S62-65A (DU79061).

Flag-NIX S62A construct was created using site-directed mutagenesis on Flag-NIX pBabe (DU49760). Primers used were forward: ACGTACCAGCCTCATCCTCCAT and reverse: ATGAGGCTGGTACGTGTTCCA.

### Cell Culture

ARPE-19 cells were cultured in DMEM/F12 media supplemented with 10-15% fetal bovine serum, 2 mM L-glutamine, 100 U/ml penicillin, and 0.1 mg/ml streptomycin. SH-SY5Y cells were cultured in DMEM/F12 media supplemented with 15% fetal bovine serum, 2 mM L-glutamine, 100 U/ml penicillin, and 0.1 mg/ml streptomycin. HEK293FT cells were cultured in DMEM supplemented with 10% fetal bovine serum, 2 mM L-glutamine, 100 U/ml penicillin, and 0.1 mg/ml streptomycin. Cells were cultured at 37°C with 5% CO_2_ in a humidified incubator. For hypoxic conditions, cells were grown at 37°C with 1% O_2_ and 5% CO_2_ in a humidified hypoxic chamber.

Stable cell lines were generated using retrovirus. To generate retroviral particles, 6 μg of DNA vector encoding the protein of interest, 3.8 μg GAG/POL and 2.2 μg vesicular stomatitis virus G protein (VSV-G) (Clontech) were incubated in 300 μl Opti-MEM. Separately, 36 μl of Lipofectamine 2000 was incubated in 300 μl Opti-MEM. Both mixes were incubated for 5 min at room temperature before combining them and incubating for a further 10 min. This was then added dropwise to a 10 cm dish of HEK-293FT cells of 60-70% confluency containing 5 ml of Opti-MEM. After 4 h, Opti-MEM was removed and replaced with growth media for 16 h. The virus was then harvested and added to the desired cells at 60-70% confluency in the presence of 10 mg/ml polybrene. After 24-48 h of transduction, cells were selected with 2 μg/ml puromycin (Sigma) or 500 μg/ml hygromycin (Source Bioscience). Stable pools were then used for experiments.

The ULK1 KO ARPE-19 and AMPKα1/α2 DKO ARPE-19 cells were generated as described previously (Longo et al., 2024). The NIX KO and NIX/BNIP3 DKO ARPE-19 cells were generated as described previously (Bishnu et al., 2026, Wilhelm et al., 2022).

To generate the PKM2 KO (SH-SY5Y) and PKM KO (ARPE-19) cell lines, CRISPR/Cas9 was used. The guides used were designed by Thomas Macartney at the MRC PPU Reagents & Services. The guide RNAs used in both ARPE-19 and SH-SY5Y cells targeted exon 2 of the *PKM* gene (sense: GCATCTGTACCATTGGTGAGTGGG and antisense: GCCAGTGTTCCGGGCTGTGATGGG). Cell transfections were carried out at around 60% confluency. The targeting guideRNAs were cotransfected into cells using 23-polyethylenimine (PEI, Polysciences). After 24 h, the cells were selected using 10 μg/ml puromycin (Sigma) for 48 h. After a recovery period, the cells were diluted and plated to allow for single colony isolation. Colonies were expanded before confirming KO using immunoblotting and DNA sequencing.

### Cell Lysate Preparation and Western Blot Analysis

Cells were lysed with lysis buffer (50 mM HEPES pH 7.4, 150 mM NaCl, 1 mM EDTA, 10% (v/v) glycerol, 0.5% (v/v) NP-40) supplemented with 1mM DTT, phosphatase inhibitor cocktail (115 mM sodium molybdate, 400 mM sodium tartrate, 1 M β-glycerophosphate, 100 mM sodium fluoride, 100 mM sodium orthovanadate), and EDTA-free protease inhibitor cocktail (Roche). Lysate concentrations were then quantified to allow equal loading (typically 10 μg for ARPE-19 cells and 30 μg for SH-SY5Y cells) on 6-14% Bis-Tris gels for ARPE-19 cells (except when blotting for LC3 which was run on a 13% Tris-Glycine gel) or varying acrylamide concentrations of Tris-Glycine gels for SH-SY5Y cells. Gels were transferred to either 0.45 μm nitrocellulose or polyvinylidene fluoride (PVDF) membrane and blocked in 5% milk in TBS supplemented with Tween-20. Membranes were probed with primary antibody overnight at 4°C and washed with TBS-Tween before incubation with HRP-conjugated secondary antibodies for 1 h at room temperature. Signal detection was performed using ECL (Biorad) and Biorad Chemidoc imager (for ARPE-19 cells) or exposed to X-Ray film (for SH-SY5Y cells).

### Phosphatase Assay

Cells were lysed (see Cell Lysate Preparation above) but without the phosphatase inhibitor cocktail. Lysate concentrations were adjusted and incubated with 15 µl of HA-tagged beads (MRC PPU Reagents & Services) for 4 h at 4°C on a rotor (20 rpm). Following incubation, the beads were centrifuged and washed twice in lysis buffer and once in λ-phosphatase buffer (). The beads were resuspended in 45 µl of λ-phosphatase buffer and divided into three reactions. The first reaction contained λ-phosphatase buffer only, the second contained λ-phosphatase buffer and 0.02 mg/ml λ-phosphatase, while the third contained λ-phosphatase buffer, 0.02 mg/ml λ-phosphatase and 10 mM EDTA. The reactions were incubated at 30°C for 30 min shaking before the beads underwent centrifugation and two washes in lysis buffer. The beads were eluted at 75°C for 5-8 min and separated from the beads using a Spin-X column (Merck).

### Phospho Mapping

Following cell lysis, protein concentrations were quantified and 15-20 mg of protein was incubated with 50 µl of anti-Flag M2 Affinity Beads (MRC PPU Reagents & Services) for 4 h at 4°C on a rotor (20 rpm). Following incubation, the beads were centrifuged and washed once in lysis buffer and twice in PBS. Beads were then incubated at 75°C for 5-8 min to elute protein and separate from the beads using a Spin-X column (Merck). Samples were resolved on 4-12% Bis-Tris precast gels (Millipore) and stained with InstantBlue Coomassie Stain (abcam). Stain was washed twice before bands corresponding to the approximate molecular weight of NIX were cut from the gel and diced into 1 mm sized cubes. Gel pieces were then washed in 500 µl ddH_2_O for 10 min before dehydrating in 100 µl of acetonitrile for 5 min. Gel pieces were washed in 500 µl ammonium bicarbonate for 10 min followed by 500 µl of ammonium bicarbonate/50% acetonitrile for 10 min. This step was repeated until the gel was destained from Coomassie. The gel was dehydrated in 500 µl acetonitrile for 5 min before reswelling in 50 µl of 50 mM Tris-HCl pH 8 for 5 min. The gel was washed in 500 µl of ddH_2_O for 10 min, 100 µl of acetonitrile for 5 min, and 50 µl of Tris-HCl pH 8 for 5 min. The gel was then incubated in 50 µl of 10 mM DTT in 50 mM Tris-HCl pH 8 for 20 min at 65°C before 50 µl of 50 mM iodoacetamide in 50 mM Tris-HCl pH 8 was added for 20 min in the dark. The samples were dehydrated using 500 µl of acetonitrile for 5 min before adding 50 µl of 10 µg/ml trypsin or Asp-N in 50 mM triethylammonium bicarbonate was added for 5 min at 30°C. More digestion buffer was added to cover the gel pieces to incubate overnight at 30°C. The next day, 100 µl acetonitrile was added to the gel for 10 min. The supernatant containing the extracted peptides were then dried using a speedvac. More peptides were extracted from the gel pieces using 100 µl of 50% acetonitrile/1% formic acid for 10 min and the supernatant was dried using a speedvac. The samples were then run on an Orbitrap Lumos mass spectrometer by the MRC-PPU Mass Spectrometry Facility.

### Immunofluorescence

Cells were seeded onto coverslips in 24-well plates. Coverslips were washed in PBS before fixing with 3.7% (w/v) formaldehyde, 200 mM HEPES pH 7 for 20 min. Coverslips were incubated for 10 min in DMEM/10 mM HEPES pH 7.4 then cells were permeabilised with 0.2% NP-40/PBS for 4 min. Following two PBS washes, the coverslips were blocked in 1% BSA/PBS for 30 min before incubation for 1 h at 37°C in primary antibodies diluted in 1% BSA/PBS. Coverslips were washed three times in PBS then incubated in Alexafluor coupled secondary antibodies in 1% BSA/PBS for 1 h at room temperature. Coverslips were washed three times in PBS and nuclei were stained with 1 μg/ml Hoescht-33258 dye (Sigma) for 5 min, if required. Coverslips were washed twice in PBS before mounting on slides using Prolong Gold Antifade with DAPI (SH-SY5Y cells, Life Technologies), or Prolong Glass/Diamond mounting solution (ARPE-19 cells, Invitrogen). Images were taken with Nikon Eclipse Ti widefield microscope or a Zeiss LSM880 Airyscan Confocal Scanning microscope. Images were processed using ImageJ or Adobe Photoshop.

### Autophagy Analyses

#### Microscopy

Cells stably expressing the *mito-*QC or *auto*-QC reporter were seeded onto coverslips in 24-well plates. Coverslips were washed in PBS before fixing with 3.7% (w/v) formaldehyde, 200 mM HEPES pH 7 for 10 min. Coverslips were incubated for 10 min in DMEM/10 mM HEPES pH 7.4. Coverslips were washed three times in PBS and nuclei were stained with 1 μg/ml Hoescht-33258 dye (Sigma) for 5 min, if required. Coverslips were washed twice in PBS before mounting on slides using Prolong Gold Antifade with DAPI (SH-SY5Y cells, Life Technologies), or Prolong Glass/Diamond mounting solution (ARPE-19 cells, Invitrogen). Images were taken with Nikon Eclipse Ti widefield microscope or a Zeiss LSM880 Airyscan Confocal Scanning microscope. Images were processed using ImageJ or Adobe Photoshop.

#### Flow Cytometry

Cells stably expressing the *mito*-QC reporter were seeded in 6cm dishes. Cells were washed in PBS then trypsinised and resuspended in PBS. Cells were centrifuged (300 x g, 3 min) before resuspending in 250 μl PBS and adding 2 ml of 3.7% (w/v) formaldehyde, 200 mM HEPES pH 7 for 30 min. After incubation, 2 ml of PBS was added before cells were centrifuged (300 x g, 3 min). Cells were then resuspended in 1% FBS/PBS. Samples were run on LSR Fortessa flow cytometer (BD Biosciences). The FSC and SSC profiles were used to gate the live cells. A negative control of cells not expressing the *mito*-QC reporter was used to gate for mCherry and GFP expression. The ratio of GFP/mCherry was used to quantify the percentage of cells undergoing mitophagy. The gate used to measure mitophagy in untreated/control conditions was applied to all other samples based on microscopy data showing 7% of cells had red-only puncta above the value of the mean.

#### Pyruvate Kinase Assay

The pyruvate kinase activity assay was performed using a Pyruvate Kinase Activity Assay Kit (*abcam*) according to the manufacturer’s instructions. For the assay, 1 μg of protein for each sample was loaded in each well.

### Statistics

Representative results of at least three independent experiments are shown in all figures. Data is presented as a mean with standard deviation. For western blotting quantification, proteins were normalised to their respective loading controls. In some instances, proteins were also normalised to control/untreated condition following normalisation to loading controls. All graphs and statistical analyses were performed using GraphPad Prism 10. Dependent on the number of conditions, a one-way ANOVA or two-way ANOVA was performed to analyse the data. Tukey’s multiple comparisons post-hoc test was used, unless stated otherwise. The number of independent experiments performed is indicated by the n number. P-values are indicated as * < 0.05, ** < 0.01, *** < 0.001, and **** < 0.0001.

## ACKNOWLEDGEMENTS

We would like to thank Dr Christina Vrahnas for initial generation of the ARPE-19 PKM KO cells and the MRC-PPU Mass Spectrometry Facility for their important contribution to this work. Thanks also to the Ganley Lab for critical reading of the manuscript and helpful discussions.

## COMPETEING INTERESTS

No competing interests declared.

## FIGURE LEGENDS

**Figure S1.**
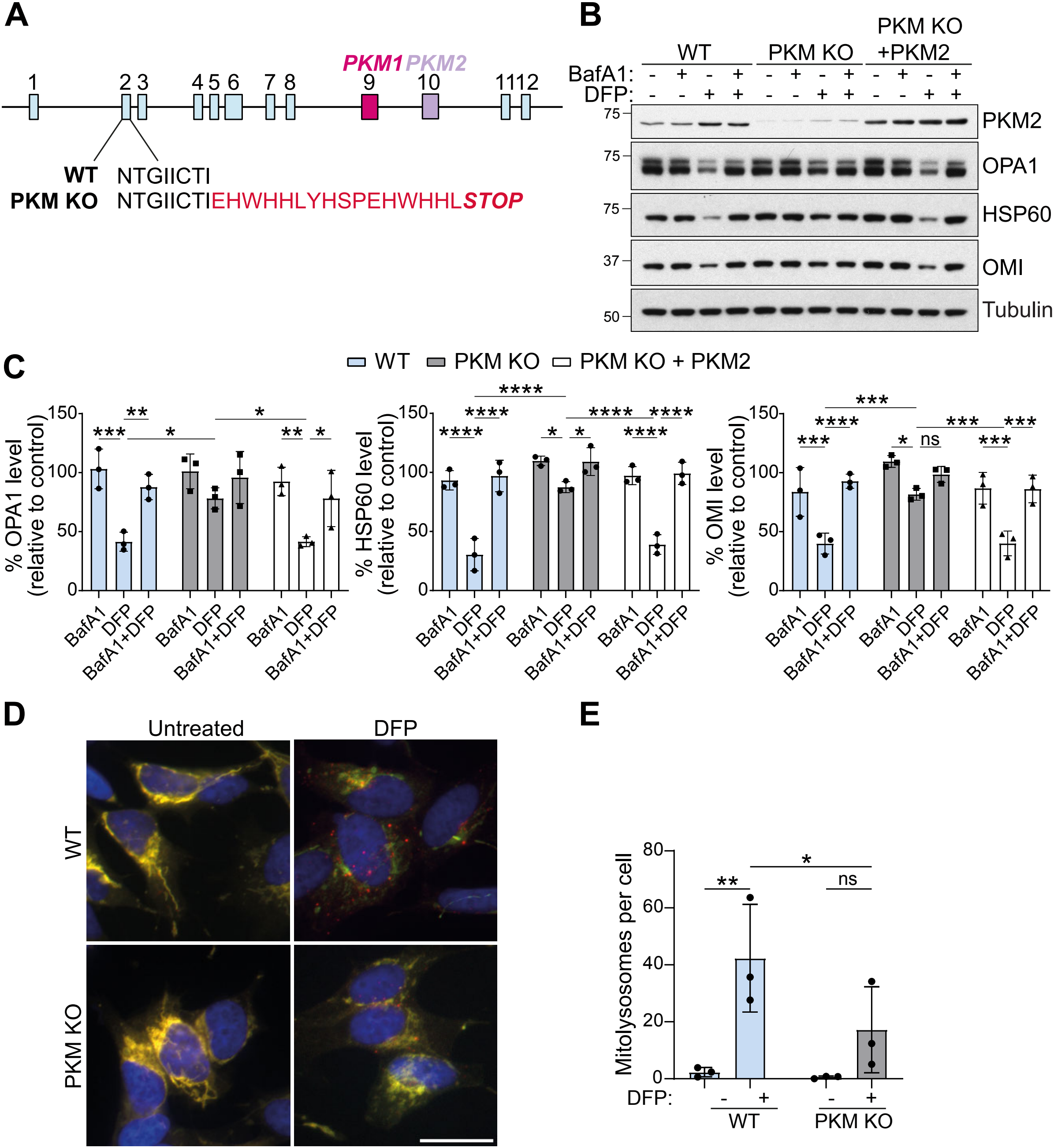
PKM is required for DFP-mediated mitophagy in ARPE19 and SH-SY5Y cells. **A.** Schematic diagram of *PKM* gene displaying the CRISPR-induced mutation present in PKM KO ARPE-19 cells **B.** Representative Immunoblot of SH-SY5Y lysates from WT, PKM KO, and PKM KO stably expressing PKM2 cells treated with 1 mM DFP for 24 h and 50 nM BafA1 for the final 16 h. **C.** Quantification of B where indicated mitochondrial proteins were normalised to tubulin before percentage of protein remaining after treatment was calculated. **D.** Representative microscopy images of WT and PKM KO *mito*-QC SH-SY5Y cells following 24 h treatment with 1 mM DFP. Scale bar = 10 µm. **E.** Quantification of data represented in D. For all quantifications, data represent means (n=3) ± SD and statistical analyses are two-way ANOVA with Tukey’s multiple comparisons post-test. * = p < 0.05, ** = p < 0.01, *** = p < 0.001, **** = p < 0.0001, ns = not significant.

**Figure S2.**
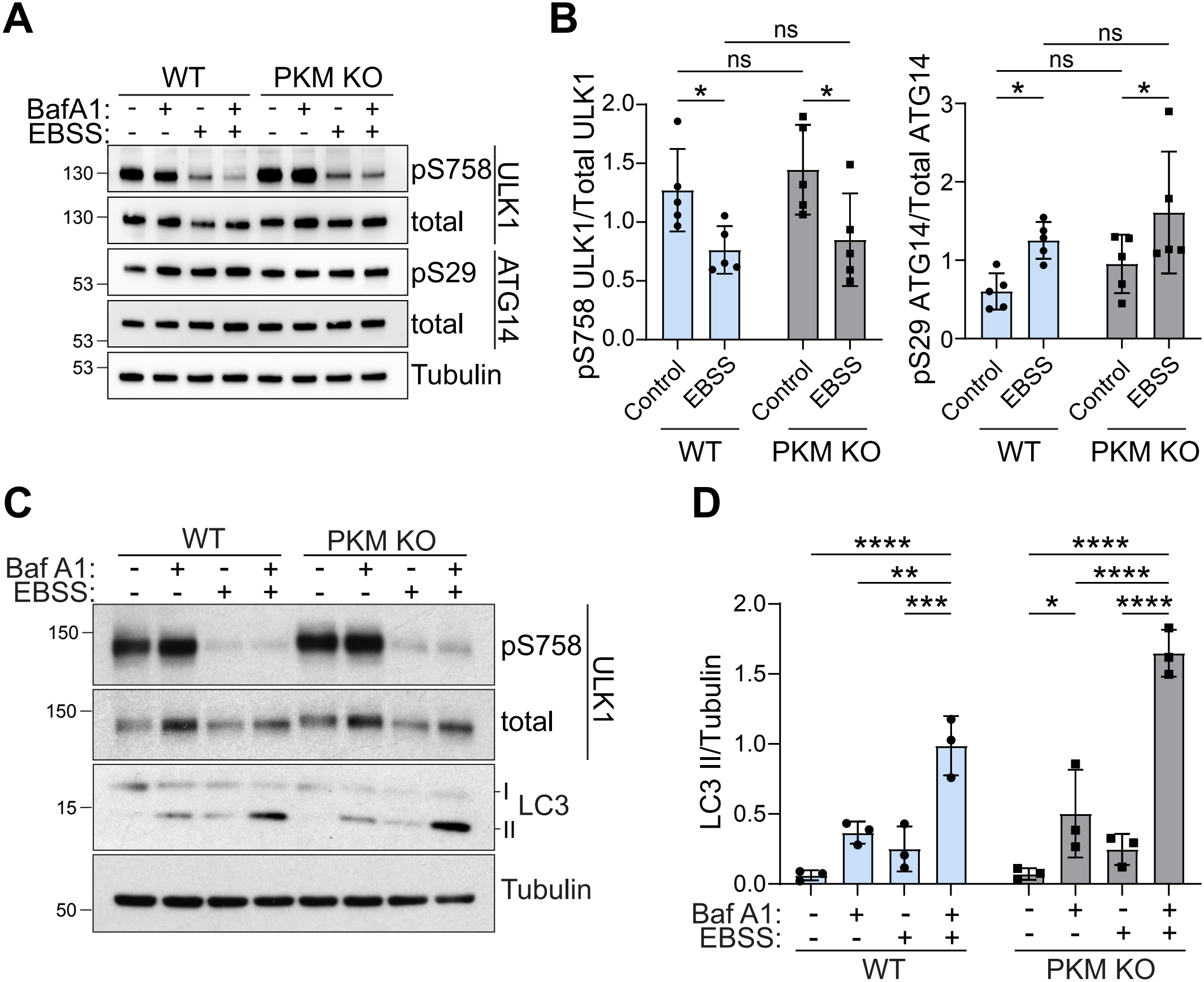
PKM is not required for starvation-induced autophagy. **A.** Immunoblotting of WT and PKM KO ARPE-19 cells following 4 h EBSS treatment and 50 nM BafA1 for the final 2 h. **B.** Quantification of data represented in A following normalisation of proteins to their respective loading control for n = 5 independent experiments. Error bars represent mean ± SD. Statistical analysis: Two-way ANOVA with Tukey’s multiple comparisons post-test. * = p < 0.05, ns = not significant.. **C.** Immunoblotting of WT and PKM KO SH-SY5Y cells following 2 h EBSS and 50 nM BafA1 treatment. **D.** Quantification of C where LC3 II was normalised to the loading control for n = 3 independent experiments. Error bars represent mean ± SD. Statistical analysis: Two-way ANOVA with Tukey’s multiple comparisons post-test. * = p < 0.05, ** = p < 0.01, *** = p < 0.001, **** = p < 0.0001.

**Figure S3.**
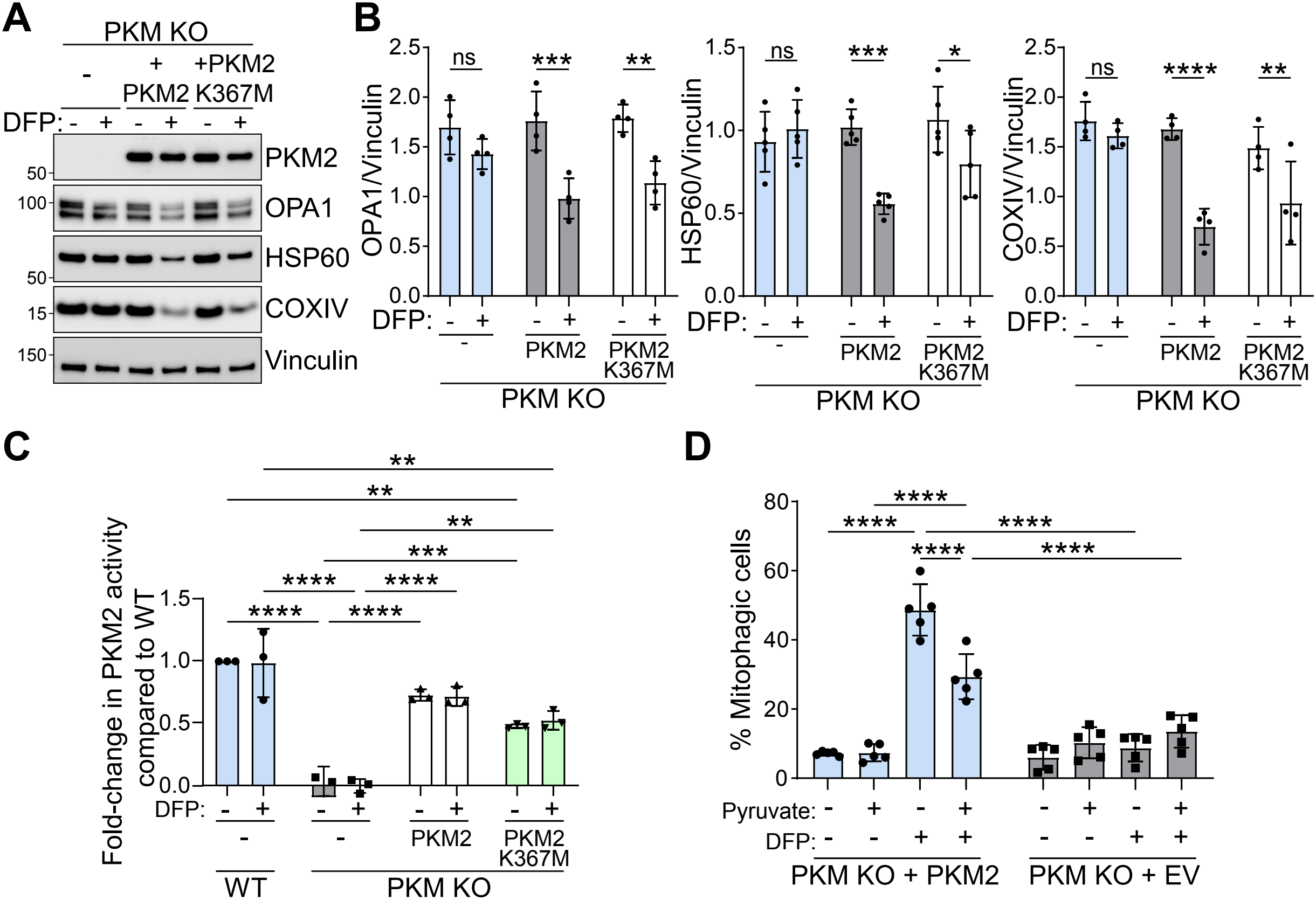
PKM2 K367M retains catalytic activity and does not disrupt mitophagy. **A.** Immunoblotting of PKM KO ARPE-19 cells stably expressing PKM2 or PKM2 K367M following 1 mM DFP treatment for 30 h. **B.** Quantification of data represented in A from n=4 independent experiments. **C.** Fold-change in pyruvate kinase activity in WT, PKM KO, PKM KO + PKM2, and PKM KO + PKM2 K367M ARPE-19 cells following 30 h treatment with 1 mM DFP from n=3 independent experiments. **D.** Percentage of cells undergoing mitophagy in PKM KO + PKM2 and PKM KO + EV *mito-*QC ARPE-19 cells by flow cytometry analysis following 24 h treatment with 1 mM DFP and 1 mM sodium pyruvate. for n = 3 independent experiments. All quantifications: data represent mean ± SD. Statistical analysis: Two-way ANOVA with Tukey’s multiple comparisons post-test. * = p < 0.05, ** = p < 0.01, *** = p < 0.001, **** = p < 0.0001, ns = not significant.

**Figure S4.**
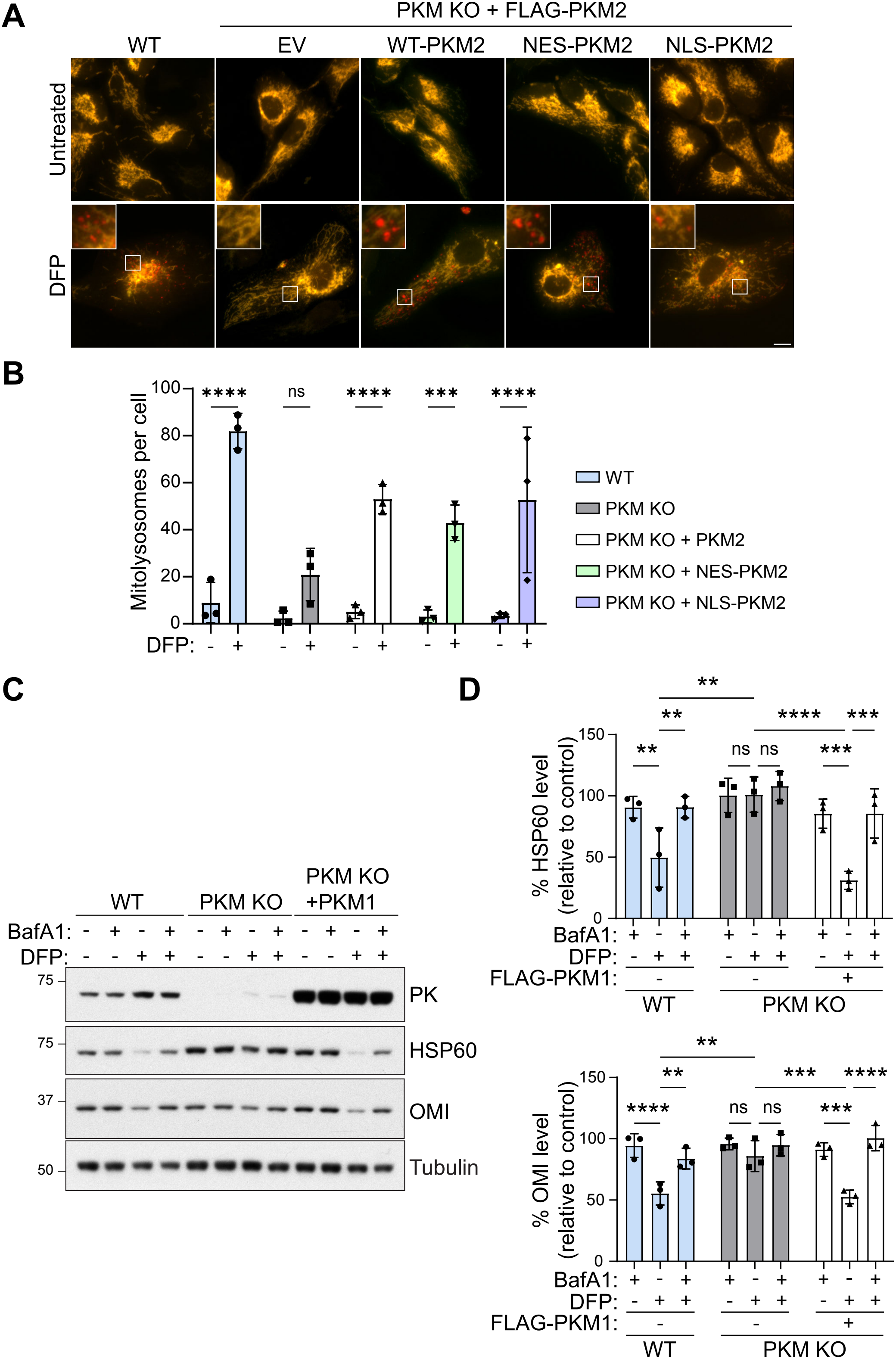
Mitophagy does not require the nuclear localisation of PKM2. **A.** Representative microscopy images of WT and PKM KO *mito*-QC ARPE-19 cells stably empty vector (EV), PKM2, PKM2 tagged with a nuclear export signal (NES), or PKM2 tagged with a nuclear localisation signal (NLS), following 24 h treatment with 1 mM DFP. **B.** Quantification of data represented in A. **C.** Immunoblotting of SH-SY5Y lysates from indicated cells (WT, PKM KO and PKM KO stably expressing PKM1) following 24 h treatment with 1 mM and 50 nM BafA1 for the final 16 h. **D.** Quantification of C where proteins were normalised to their respective loading control before determining the percentage remaining following treatment. All quantifications: data represent means (n = 3) ± SD. Statistical analyses: two-way ANOVA with Tukey’s multiple comparisons post-test. * = p < 0.05, ** = p < 0.01, *** = p < 0.001, **** = p < 0.0001, ns = not significant.

**Figure S7.**
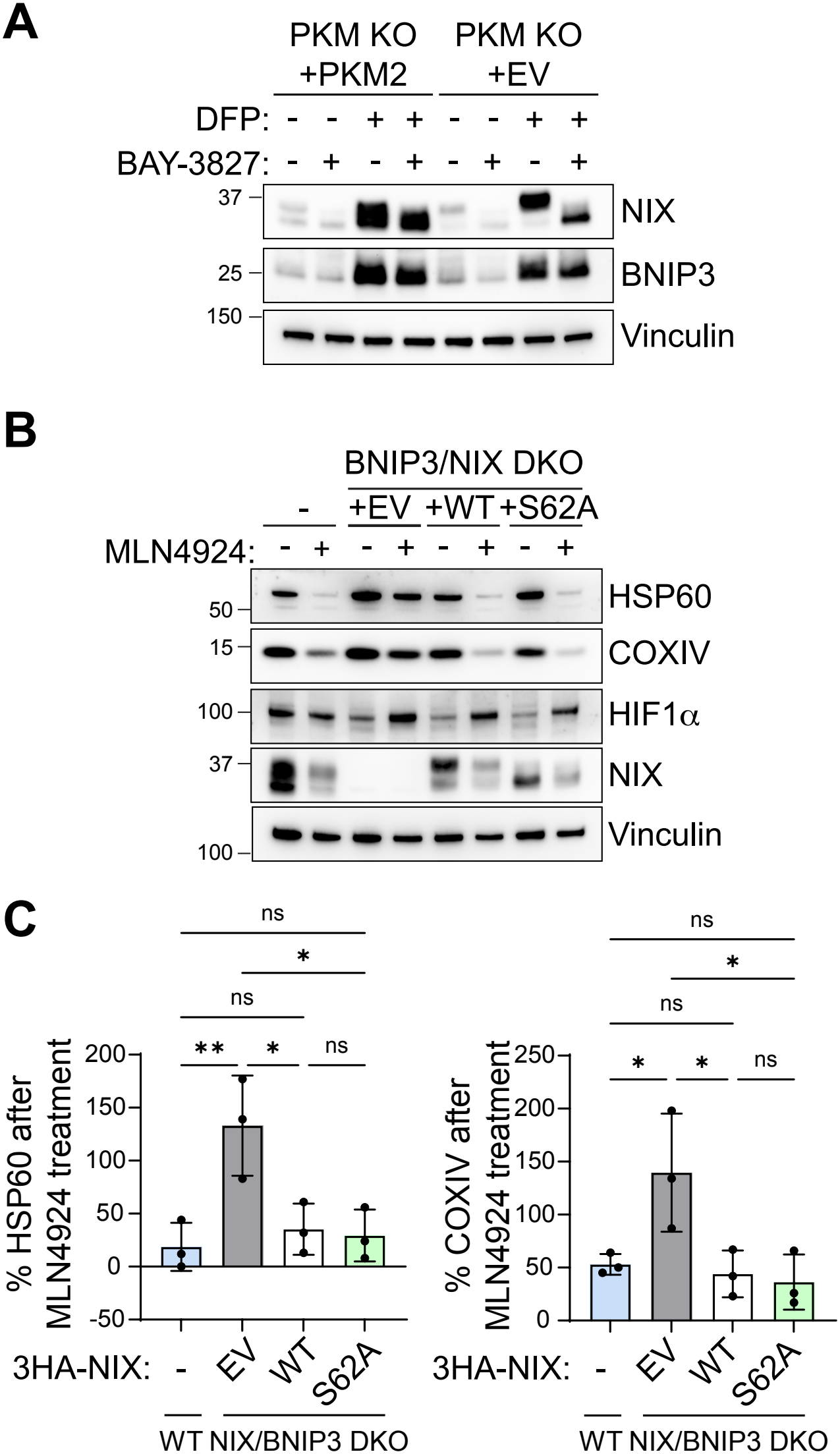
AMPK-mediated phosphorylation of NIX. **A.** Immunoblotting of PKM KO ARPE-19 expressing PKM2 or empty vector (EV) following 24 h treatment with 0.01% DMSO, 1 mM DFP, and 5 µM BAY-3827. **B.** Immunoblotting of WT and BNIP3/NIX DKO cells expressing empty vector (EV), Flag-NIX, or Flag-NIX S62A following 48 h treatment with 0.01% DMSO or 1 µM MLN4924. **C.** Quantification of B where proteins were normalised to their respective loading controls before percentage of protein remaining after treatment was calculated. Data represent means (n = 3) ± SD. Statistical analyses: One-way ANOVA with Tukey’s multiple comparisons post-test. * = p < 0.05, ** = p < 0.01, ns = not significant.

## REFERENCES

Adriaenssens, E., Schaar, S., Cook, A. S. I., Stuke, J. F. M., Sawa-Makarska, J., Nguyen, T. N., Ren, X., Schuschnig, M., Romanov, J., Khuu, G., Lazarou, M., Hummer, G., Hurley, J. H. & Martens, S. 2024. Reconstitution of BNIP3/NIX-mediated autophagy reveals two pathways and hierarchical flexibility of the initiation machinery. bioRxiv, Preprint.

Allen, G. F., Toth, R., James, J. & Ganley, I. G. 2013. Loss of iron triggers PINK1/Parkin-independent mitophagy. EMBO Rep, 14, 1127–35.

Bishnu, A., Zapata-Munoz, J., Taylor, R. W., Sakamoto, K. & Ganley, I. G. 2026. Activation of AMPK as a therapeutic strategy for FBXL4-related mitochondrial DNA depletion syndrome. EMBO Mol Med, 18, 3109–3136.

Bollenbach, T. J., Mesecar, A. D. & Nowak, T. 1999. Role of lysine 240 in the mechanism of yeast pyruvate kinase catalysis. Biochemistry, 38, 9137–45.

Bosshart, P. D., Charles, R. P., Garibsingh, R. A., Schlessinger, A. & Fotiadis, D. 2021. SLC16 Family: From Atomic Structure to Human Disease. Trends Biochem Sci, 46, 28–40.

Bunker, E. N., Le Guerroue, F., Wang, C., Strub, M. P., Werner, A., Tjandra, N. & Youle, R. J. 2023. Nix interacts with WIPI2 to induce mitophagy. EMBO J, 42, e113491.

Christofk, H. R., Vander Heiden, M. G., Harris, M. H., Ramanathan, A., Gerszten, R. E., Wei, R., Fleming, M. D., Schreiber, S. L. & Cantley, L. C. 2008. The M2 splice isoform of pyruvate kinase is important for cancer metabolism and tumour growth. Nature, 452, 230–3.

Dale, S., Wilson, W. A., Edelman, A. M. & Hardie, D. G. 1995. Similar substrate recognition motifs for mammalian AMP-activated protein kinase, higher plant HMG-CoA reductase kinase-A, yeast SNF1, and mammalian calmodulin-dependent protein kinase I. FEBS Lett, 361, 191–5.

Dombrauckas, J. D., Santarsiero, B. D. & Mesecar, A. D. 2005. Structural basis for tumor pyruvate kinase M2 allosteric regulation and catalysis. Biochemistry, 44, 9417–29.

Du, Y., Li, J., Dai, Z., Chen, Y., Zhao, Y., Liu, X., Xia, T., Zhu, P. & Wang, Y. 2024. Pyruvate kinase M2 sustains cardiac mitochondrial quality surveillance in septic cardiomyopathy by regulating prohibitin 2 abundance via S91 phosphorylation. Cell Mol Life Sci, 81, 254.

Esteban-Martinez, L., Sierra-Filardi, E., Mcgreal, R. S., Salazar-Roa, M., Marino, G., Seco, E., Durand, S., Enot, D., Grana, O., Malumbres, M., Cvekl, A., Cuervo, A. M., Kroemer, G. & Boya, P. 2017. Programmed mitophagy is essential for the glycolytic switch during cell differentiation. EMBO J, 36, 1688–1706.

Ganley, I. G. & Simonsen, A. 2022. Diversity of mitophagy pathways at a glance. J Cell Sci, 135.

Gao, X., Wang, H., Yang, J. J., Liu, X. & Liu, Z. R. 2012. Pyruvate kinase M2 regulates gene transcription by acting as a protein kinase. Mol Cell, 45, 598–609.

Israelsen, W. J. & Vander Heiden, M. G. 2015. Pyruvate kinase: Function, regulation and role in cancer. Semin Cell Dev Biol, 43, 43–51.

Jiang, Y., Wang, Y., Wang, T., Hawke, D. H., Zheng, Y., Li, X., Zhou, Q., Majumder, S., Bi, E., Liu, D. X., Huang, S. & Lu, Z. 2014. PKM2 phosphorylates MLC2 and regulates cytokinesis of tumour cells. Nat Commun, 5, 5566.

Kazyken, D., Dame, S. G., Wang, C., Wadley, M. & Fingar, D. C. 2024. Unexpected roles for AMPK in the suppression of autophagy and the reactivation of MTORC1 signaling during prolonged amino acid deprivation. Autophagy, 20, 2017–2040.

Lee, J., Kim, H. K., Han, Y. M. & Kim, J. 2008. Pyruvate kinase isozyme type M2 (PKM2) interacts and cooperates with Oct-4 in regulating transcription. Int J Biochem Cell Biol, 40, 1043–54.

Lemos, C., Schulze, V. K., Baumgart, S. J., Nevedomskaya, E., Heinrich, T., Lefranc, J., Bader, B., Christ, C. D., Briem, H., Kuhnke, L. P., Holton, S. J., Bomer, U., Lienau, P., von Nussbaum, F., Nising, C. F., Bauser, M., Hagebarth, A., Mumberg, D. & Haendler, B. 2021. The potent AMPK inhibitor BAY-3827 shows strong efficacy in androgen-dependent prostate cancer models. Cell Oncol (Dordr), 44, 581–594.

Liu, V. M., Howell, A. J., Hosios, A. M., Li, Z., Israelsen, W. J. & Vander Heiden, M. G. 2020. Cancer-associated mutations in human pyruvate kinase M2 impair enzyme activity. FEBS Lett, 594, 646–664.

Liu, X., Yan, Q., Liu, X., Wei, W., Zou, L., Zhao, F., Zeng, S., Yi, L., Ding, H., Zhao, M., Chen, J. & Fan, S. 2024. PKM2 induces mitophagy through the AMPK-mTOR pathway promoting CSFV proliferation. J Virol, 98, e0175123.

Longo, M., Bishnu, A., Risiglione, P., Montava-Garriga, L., Cuenco, J., Sakamoto, K., Mackintosh, C. & Ganley, I. G. 2024. Opposing roles for AMPK activation in regulating distinct mitophagy pathways. Molecular Cell.

Luo, W., Hu, H., Chang, R., Zhong, J., Knabel, M., O’meally, R., Cole, R. N., Pandey, A. & Semenza, G. L. 2011. Pyruvate kinase M2 is a PHD3-stimulated coactivator for hypoxia-inducible factor 1. Cell, 145, 732–44.

Macvicar, T. D. & Lane, J. D. 2014. Impaired OMA1-dependent cleavage of OPA1 and reduced DRP1 fission activity combine to prevent mitophagy in cells that are dependent on oxidative phosphorylation. J Cell Sci, 127, 2313–25.

Marinkovic, M., Sprung, M. & Novak, I. 2021. Dimerization of mitophagy receptor BNIP3L/NIX is essential for recruitment of autophagic machinery. Autophagy, 17, 1232–1243.

Martens, S. & Ganley, I. G. 2026. Regulation and roles of mammalian mitophagy. Nat Rev Mol Cell Biol.

Myers, R. W., Guan, H. P., Ehrhart, J., Petrov, A., Prahalada, S., Tozzo, E., Yang, X., Kurtz, M. M., Trujillo, M., Gonzalez Trotter, D., Feng, D., Xu, S., Eiermann, G., Holahan, M. A., Rubins, D., Conarello, S., Niu, X., Souza, S. C., Miller, C., Liu, J., Lu, K., Feng, W., Li, Y., Painter, R. E., Milligan, J. A., He, H., Liu, F., Ogawa, A., Wisniewski, D., Rohm, R. J., Wang, L., Bunzel, M., Qian, Y., Zhu, W., Wang, H., Bennet, B., Lafranco Scheuch, L., Fernandez, G. E., Li, C., Klimas, M., Zhou, G., VAN Heek, M., Biftu, T., Weber, A., Kelley, D. E., Thornberry, N., Erion, M. D., Kemp, D. M. & Sebhat, I. K. 2017. Systemic pan-AMPK activator MK-8722 improves glucose homeostasis but induces cardiac hypertrophy. Science, 357, 507–511.

Novak, I., Kirkin, V., Mcewan, D. G., Zhang, J., Wild, P., Rozenknop, A., Rogov, V., Lohr, F., Popovic, D., Occhipinti, A., Reichert, A. S., Terzic, J., Dotsch, V., Ney, P. A. & Dikic, I. 2010. Nix is a selective autophagy receptor for mitochondrial clearance. EMBO Rep, 11, 45–51.

Ordureau, A., Kraus, F., Zhang, J., An, H., Park, S., Ahfeldt, T., Paulo, J. A. & Harper, J. W. 2021. Temporal proteomics during neurogenesis reveals large-scale proteome and organelle remodeling via selective autophagy. Mol Cell, 81, 5082–5098 e11.

Park, J. M., Lee, D. H. & Kim, D. H. 2023. Redefining the role of AMPK in autophagy and the energy stress response. Nat Commun, 14, 2994.

Rogov, V. V., Suzuki, H., Marinkovic, M., Lang, V., Kato, R., Kawasaki, M., Buljubasic, M., Sprung, M., Rogova, N., Wakatsuki, S., Hamacher-Brady, A., Dotsch, V., Dikic, I., Brady, N. R. & Novak, I. 2017. Phosphorylation of the mitochondrial autophagy receptor Nix enhances its interaction with LC3 proteins. Sci Rep, 7, 1131.

Semenza, G. L. 2010. HIF-1: upstream and downstream of cancer metabolism. Curr Opin Genet Dev, 20, 51–6.

Semenza, G. L., Roth, P. H., Fang, H. M. & Wang, G. L. 1994. Transcriptional regulation of genes encoding glycolytic enzymes by hypoxia-inducible factor 1. J Biol Chem, 269, 23757–63.

Soucy, T. A., Smith, P. G., Milhollen, M. A., Berger, A. J., Gavin, J. M., Adhikari, S., Brownell, J. E., Burke, K. E., Cardin, D. P., Critchley, S., Cullis, C. A., Doucette, A., Garnsey, J. J., Gaulin, J. L., Gershman, R. E., Lublinsky, A. R., Mcdonald, A., Mizutani, H., Narayanan, U., Olhava, E. J., Peluso, S., Rezaei, M., Sintchak, M. D., Talreja, T., Thomas, M. P., Traore, T., Vyskocil, S., Weatherhead, G. S., Yu, J., Zhang, J., Dick, L. R., Claiborne, C. F., Rolfe, M., Bolen, J. B. & Langston, S. P. 2009. An inhibitor of NEDD8-activating enzyme as a new approach to treat cancer. Nature, 458, 732–6.

van Laar, V. S., Arnold, B., Cassady, S. J., Chu, C. T., Burton, E. A. & Berman, S. B. 2011. Bioenergetics of neurons inhibit the translocation response of Parkin following rapid mitochondrial depolarization. Hum Mol Genet, 20, 927–40.

Wei, Y., Chiang, W. C., Sumpter, R., JR., Mishra, P. & Levine, B. 2017. Prohibitin 2 Is an Inner Mitochondrial Membrane Mitophagy Receptor. Cell, 168, 224–238 e10.

Wilhelm, L. P., Zapata-Munoz, J., Villarejo-Zori, B., Pellegrin, S., Freire, C. M., Toye, A. M., Boya, P. & Ganley, I. G. 2022. BNIP3L/NIX regulates both mitophagy and pexophagy. EMBO J, 41, e111115.

Yang, W. & Lu, Z. 2015. Pyruvate kinase M2 at a glance. J Cell Sci, 128, 1655–60.

Yang, W., Xia, Y., Hawke, D., Li, X., Liang, J., Xing, D., Aldape, K., Hunter, T., Alfred Yung, W. K. & Lu, Z. 2012. PKM2 phosphorylates histone H3 and promotes gene transcription and tumorigenesis. Cell, 150, 685–96.

Yang, W., Xia, Y., Ji, H., Zheng, Y., Liang, J., Huang, W., Gao, X., Aldape, K. & Lu, Z. 2011. Nuclear PKM2 regulates beta-catenin transactivation upon EGFR activation. Nature, 480, 118–22.

Zachari, M. & Ganley, I. G. 2017. The mammalian ULK1 complex and autophagy initiation. Essays Biochem, 61, 585–596.

Zhao, J. F., Rodger, C. E., Allen, G. F. G., Weidlich, S. & Ganley, I. G. 2020. HIF1alpha-dependent mitophagy facilitates cardiomyoblast differentiation. Cell Stress, 4, 99–113.

